# Real-time imaging of single receptor–cargo entry into a biomimetic peroxisomal pore

**DOI:** 10.64898/2026.12.17.774520

**Authors:** Shuo Wang, Eva Bertosin, Jeyaram Ramu, Eli O. van der Sluis, Jacob W.J. Kerssemakers, Vasista Adupa, Maja Napieraj, Yunshi Yang, Dimphna H. Meijer, Patrick R. Onck, Cees Dekker

## Abstract

Unlike most cell organelles, peroxisomes import proteins from the cytosol in a folded state, but how they accomplish that remains unknown. The tyrosine/glycine-rich intrinsically disordered domain of Pex13 was proposed to form a selective nanopore barrier, across which the receptor Pex5 carries cargo proteins. Here we engineer biomimetic peroxisomal pores by grafting Pex13 domains inside an 11-nm DNA-origami nanopore in a lipid bilayer. Single-pore optical recordings show individual Pex5-cargo complexes entering these Pex13 pores in real time, revealing two distinct populations that differ in blockade depths and (sub-)second durations. No events occur for cargo alone or in serine/glycine Pex13 mutant pores — demonstrating selective protein import. Molecular dynamics simulations show that cargo binding releases Pex5 from autoinhibition, allowing cargo penetration into the pore with two entry modes. These single-molecule findings elucidate the molecular mechanism of protein import into peroxisomes.

---

Peroxisomes carry out fatty-acid oxidation and detoxification of reactive oxygen species, which is essential for human health (*1, 2*). Their dysfunction causes severe diseases, including Zellweger spectrum disorders resulting from defective matrix protein import (*3, 4*). Peroxisomes import their matrix proteins in a fully folded and even oligomeric state (*5*), which contrasts with the protein-unfolding import pathways that mediate protein translocation across most other organellar membranes, including those of the endoplasmic reticulum and mitochondria (*6, 7*). Most peroxisomal matrix proteins contain a C-terminal peroxisomal targeting signal 1 which is recognized by the tetratricopeptide repeat (TPR) domain of Pex5 (Pex5TPR) (*8*), the shuttling receptor protein that is thought to deliver the cargo protein in a folded state across the peroxisomal membrane into the peroxisome.

Previous studies have implicated the peroxisomal proteins (peroxins) Pex5, Pex13 and Pex14 as key components of the import machinery (*9, 10*). The transport receptor Pex5 contains a folded TPR domain and an N-terminal intrinsically disordered region (IDR) that is enriched in aromatic WxxxF/Y motifs, where ‘x’ denotes any residue (*8, 11, 12*); these motifs interact with the peroxisomal membrane proteins Pex13 and Pex14 (*9, 11, 13, 14*). Loss of Pex13 abolished all cargo import (*15, 16*), whereas import remained, albeit reduced, in organisms lacking Pex14 (*15, 17*). Although early work suggested that Pex5 formed the pore, recent work instead placed Pex13 at the core of the translocon (*14, 18*). In particular, the N-terminal IDR of Pex13, which contains tyrosine/glycine YG repeats (Pex13YG), has been proposed to form a selective permeability meshwork at the peroxisomal membrane that permits receptor-mediated transport while excluding most other proteins (*14*). This closely resembles the nuclear pore complex (NPC), in which selective transport is mediated by the phenylalanine/glycine FG repeats of nucleoporins (*19*). A competing model suggested transient protein transport through liquid–liquid phase separation of Pex13 with Pex5–cargo and Pex14 (*18*). In both models, the aromatic YG repeats of Pex13 are essential for Pex5-cargo entry. While key elements were identified, the molecular mechanism of protein import into peroxisomes remains unresolved (Fig. 1A, left).

**Fig. 1.**
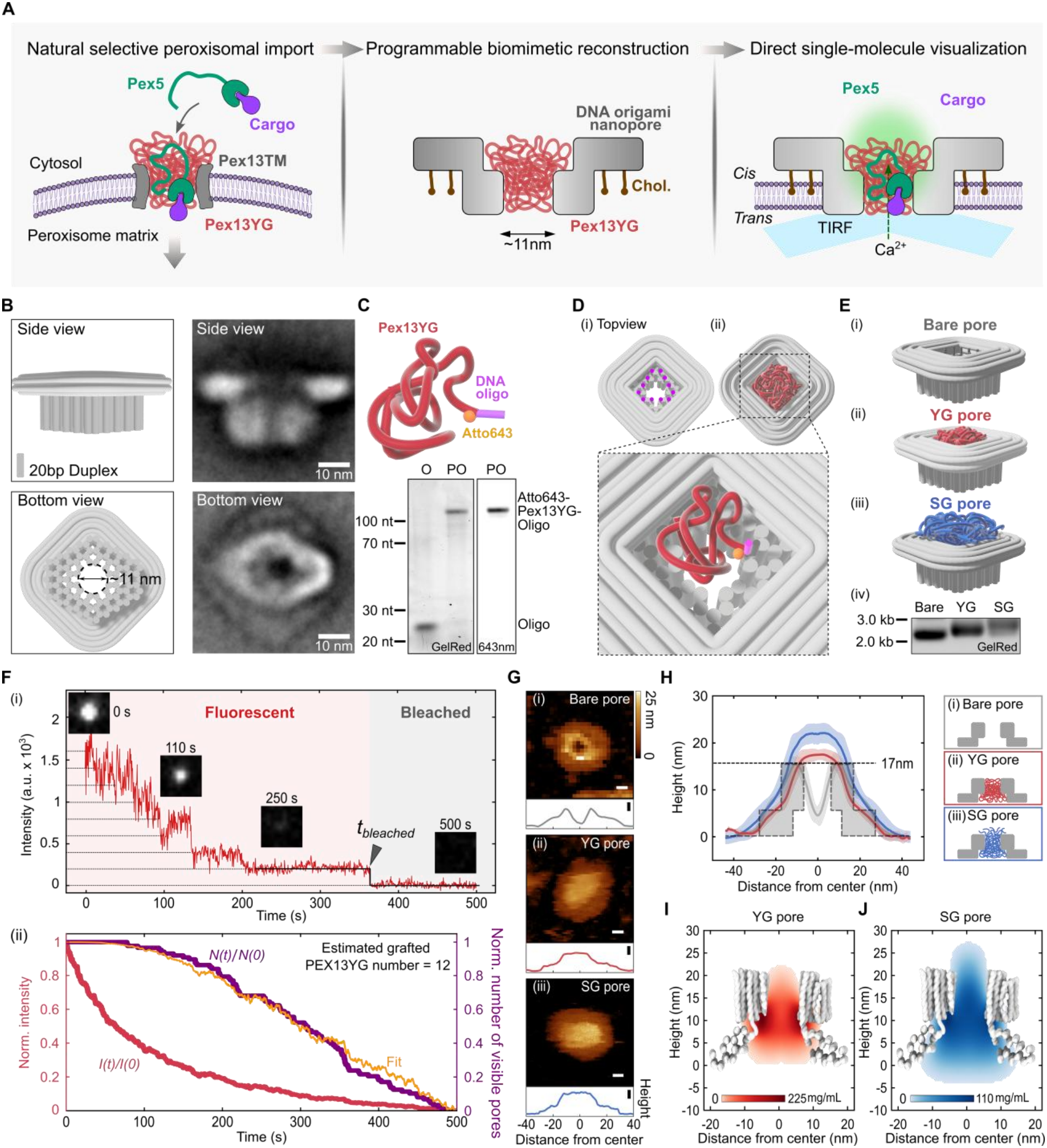
Engineering a minimal biomimetic peroxisomal pore. (**A**) Design of our reductionist strategy to dissect peroxisomal protein import. A minimal biomimetic peroxisomal pore was engineered by grafting the Pex13 YG-repeat domain onto DNA origami nanopores, enabling direct single-molecule visualization of Pex5–cargo entry. Pex13TM, the transmembrane segments of Pex13; Pex13YG, the N-terminal IDR of Pex13 containing tyrosine- and glycine-rich repeats; Chol., cholesterol anchors on the DNA origami nanopore. (**B**) Structural design and TEM characterization of the DNA nanopore. Left, schematic representation of the 11 nm-diameter lumen formed by bundled DNA duplexes. Right, class-average TEM images showing side and bottom views of the DNA nanopore. (**C**) Site-specific conjugation of a cysteine-containing Pex13 YG-repeat domain (Pex13YG), fluorescently labeled with Atto643, to an amino-modified DNA oligonucleotide through SMCC crosslinking (Pex13YG-Oligo), verified by denaturing PAGE. The gel was imaged after GelRed staining (left) and at 643 nm excitation (right); co-migration of the conjugate band in both channels confirms conjugation. (O, free Oligo; PO, Atto643-Pex13YG-Oligo conjugate). (**D**) Programmable nanoscale organization of Pex13YG on DNA nanopores through hybridization of Pex13YG-Oligo conjugates (red-magenta) to 12 complementary DNA anchor strands (dark grey), shown enlarged in (ii). (**E**) Assembly of (i) bare, (ii) Pex13YG-, and (iii) Pex13SG-grafted DNA nanopores (YG and SG pores, respectively), confirmed by agarose gel electrophoresis (iv). (**F**) Quantification of the Pex13YG grafting stoichiometry on individual DNA nanopores. (i) Representative photobleaching trace of Atto643-Pex13YG that was grafted onto a DNA nanopore. *t*_bleached_, the time to complete photobleaching. (ii) Stochastic model-based estimation of the Pex13YG grafting number from ensemble photobleaching traces. With a 65% labeling efficiency of Pex13YG from LC–MS, the number Pex13YG molecules per nanopore is estimated to be 11.4 ± 1.1 (mean ± SD). Data was obtained from 88 YG pores. (**G)** AFM images of (i) bare, (ii) YG, and (iii) SG pores. Scale bars, 10 nm. (**H**) Mean cross-sectional height profiles of bare (grey), YG (red), and SG (blue) pores measured across the center of AFM images like in panel G. Data in H panel were obtained from 40 bare pores, 64 YG pores, and 88 SG pores. (**I**-**J**) Protein density maps of Pex13YG (**I**) and Pex13SG (**J**) grafted onto the DNA origami nanopore, from MD simulations.

Resolving this is challenging for traditional approaches. A recent structural study revealed dodecameric Pex13 assemblies with different diameters, suggesting the Pex13 pore to be dynamic with an iris-like diameter (*20*). The intrinsically disordered and dynamic Pex13YG meshwork could not be resolved; however hydrogels and condensates were used to measure the equilibrium partitioning of Pex5–cargo into a Pex13YG phase (*14, 18*). Electrophysiological studies detected ion-conducting channels after reconstituting purified peroxin subcomplexes into planar bilayers (*21*), but these preparations lacked Pex13. Cellular imaging assessed the ensemble-averaged efficiency of peroxisomal protein import (*18*). However, none of these methods so far was able to resolve the entry of single Pex5-cargo complexes into a peroxisomal pore. As a result, many basic mechanistic questions remain open at the molecular level, e.g. whether a minimal Pex13YG barrier suffices for selective entry; how YG content, stoichiometry, and pore geometry affect transport; whether entry requires bound cargo; and what the dynamics of entry events are. To address such questions, we set out to use programmable nanopore engineering for a single-molecule study of peroxisomal protein import, much like the efforts to build functional DNA-origami-based NPC mimics, which yielded a plethora of insights on the molecular mechanism of nuclear transport (*22*–*27*).

Concretely, we engineered a minimal biomimetic peroxisomal pore where Pex13 IDRs were grafted at a defined copy number onto a 11nm-diameter DNA-origami nanopore (Fig. 1A, middle). These pores were reconstituted into droplet interface bilayers (DIBs) to establish the first single-pore optical assay in which Pex5 receptors, with or without mCherry-SKL cargo, could be directly observed to enter a Pex13YG barrier in real time (Fig. 1A, right). From the ion flow through a single Pex13YG pore, we resolved individual entry events that occurred on sub-second timescales. No entry events were detected for cargo proteins alone or for pores grafted with a Pex13 variant where the aromatic tyrosines were substituted to hydrophilic serines, providing direct single-molecule evidence for a selective barrier. We also present molecular dynamics (MD) simulations showing that cargo-free Pex5 is autoinhibited and unable to penetrate through the barrier. Cargo binding releases this autoinhibition, allowing cargo-bound Pex5 to penetrate in two modes — matching the two blockade populations that we experimentally observed for cargo-bound Pex5 versus a single population for cargo-free Pex5. Together, these results show that disordered YG repeats alone are sufficient to form a receptor-selective barrier, that cargo binding controls how deeply Pex5 penetrates this barrier, and that the kinetics of single-receptor entry can be resolved.

## Programmable reconstruction of a minimal biomimetic peroxisomal pore

Using DNA-origami (*28, 29*), we engineered a nanopore that comprised two modules: a membrane-spanning channel that defines the lumen geometry, and a membrane-anchoring element that enables its stable insertion into the lipid bilayer (Fig. 1B; Fig. S1, S2A and S3) (*30*). The channel was formed by a bundle of double-stranded DNA helices that were oriented perpendicular to the lipid bilayer, generating a defined central lumen of approximately 11 nm in inner diameter (Fig. 1B; Fig. S1B). This pore size was chosen because (i) peroxisomes were reported to import folded cargo up to ~9 nm in diameter *in vivo* (*5*), (ii) an AlphaFold-Multimer prediction in which 12 Pex13 copies can assemble into a ring with an inner diameter of 10 nm (*9, 20*), and (iii) a recent preprint reporting that peroxisome pores have an iris-like adjustable diameter of 5-10 nm (*20*). The anchoring module is a square annular element with rounded corners, built from helices that were oriented parallel to the membrane plane and that were carrying cholesterol moieties on its membrane-facing surface to insert the structure into the lipid bilayer (Fig. S1C, Fig. S2B-C) (*31*). Its central opening was made larger than the channel lumen (Fig. S2B) so that the annulus did not occlude the pore entrance where peroxins were subsequently grafted. Transmission electron microscopy of purified structures confirmed the intended architecture, with lumen dimensions closely matching the design (Fig. 1B; Fig. S4).

To functionalize the pore with Pex13YG or its SG variant, we used site-specific conjugation. The 1-142 residue IDRs of Pex13 (Pex13YG) and of its tyrosine-to-serine substituted variant (Pex13SG) were expressed with a single cysteine near the N terminus, positioned to leave the YG repeat regions unperturbed. Pex13SG preserved this repeat architecture but lacked the tyrosines proposed to form a cohesive network. Each IDR domain was coupled through this cysteine to an amino-modified DNA oligonucleotide (anti-handles) by SMCC crosslinking, yielding Pex13YG–Oligo and Pex13SG–Oligo conjugates (Fig. 1C; Fig. S5A). For stoichiometry measurements, Pex13YG was additionally labeled with Atto643 prior to oligonucleotide conjugation (Fig. S5B), with one label per Pex13YG domain at 65% labeling efficiency (Fig. S6). As the Pex13YG barrier comprises 12 peroxin copies (*9, 20*), 12 complementary DNA handles were positioned near the inner edge of the lumen on the *cis*-side top surface of the membrane-spanning DNA origami channel (Fig. 1D(i)), where they remain sterically accessible for grafting of the IDR domains. Hybridization of these handles with Pex13YG–Oligo (Fig. 1D(ii)) or Pex13SG–Oligo produced ‘YG pores’ and ‘SG pores’, respectively (Fig. 1E(ii-iii)). The ungrafted scaffold served as the bare pore reference (Fig. 1E(i)). Both grafted pores migrated more slowly than the bare pore on agarose gel (Fig. 1E(iv)), confirming that the IDRs had been attached.

We verified that the assembled nanopores achieved the intended 12-copy architecture. Photobleaching traces were recorded from 88 individual nanopores grafted with Atto643–Pex13YG domains (Fig. S7A). Figure 1F(i) shows a representative bleaching curve with 8 discrete downward steps (Fig. S7B), each corresponding to the loss of one fluorophore. Due to ~65% labeling efficiency, the number of visible steps underestimates the number grafted. From such bleaching traces, we measured the fraction of 88 pores that were still fluorescent over time (purple curve in Fig. 1F(ii)) and a mean photobleaching decay (red curve in Fig. 1F(ii)). These two could be related with a stochastic model (orange fit curve in Fig. 1F(ii)) (*32*), where the fit yielded a grafting number *n* = 11.4 ± 1.1 (mean ± SD) (Fig. 1F(ii)), in excellent agreement with the intended *n* = 12 – indicating a near-complete occupancy of the 12 designed anchor sites.

The structural features associated with the Pex13YG and Pex13SG grafting were also characterized by AFM in liquid. Relative to bare pores, YG pores exhibited distinct cross-sectional height profiles: the central opening visible in bare pores was filled in, providing direct structural evidence of Pex13YG grafting onto the DNA origami scaffold (Fig. 1G–H). SG mutant pores displayed both an increased height and width relative to YG pores, consistent with a less cohesive network when the tyrosines were replaced with serines (Fig. 1H; Fig. S8) (*14, 33*). The larger spatial extent of the SG meshwork was also confirmed by MD simulations (Fig. 1I-J, see section ‘<u>Coarse-grained and all-atom molecular dynamics simulations’</u> in the Supplementary materials). Together, the photobleaching and AFM data confirm the designed nanoscale organization of Pex13 proteins on the DNA origami scaffold, providing a well-defined platform for subsequent single-pore functional measurements.

## Single-pore optical readout of biomimetic peroxisomal pores

To optically monitor the transmembrane ion flux through individual pores, the assembled nanopores were reconstituted into droplet interface bilayers (DIBs, Fig. 2A) (*34*). Each DIB was formed at the contact surface between a large (~0.5 mm diameter) lipid monolayer-coated aqueous droplet (*cis*) in a lipid/oil phase, and a lipid monolayer (*trans*) that was supported on an agarose hydrogel. Hoffman modulation contrast microscopy enabled visualization of the DIB droplet architecture (Fig. 2B). When Ca^2+^ ions flow from the *trans* side through the pores to the *cis* side, they bind the Ca^2+^-sensitive fluorescent dye Fluo-8 in the droplet, yielding a local fluorescence signal near the pore (Fig. 2C). This allows the Ca^2+^ ion flux through individual nanopores to be detected by TIRF microscopy as discrete pore-localized Fluo-8 ‘plumes’ (Fig. 2B) (*35, 36*), without the need to apply a membrane potential. This approach enables us to measure transport through individual peroxisome-mimic pores.

**Fig. 2.**
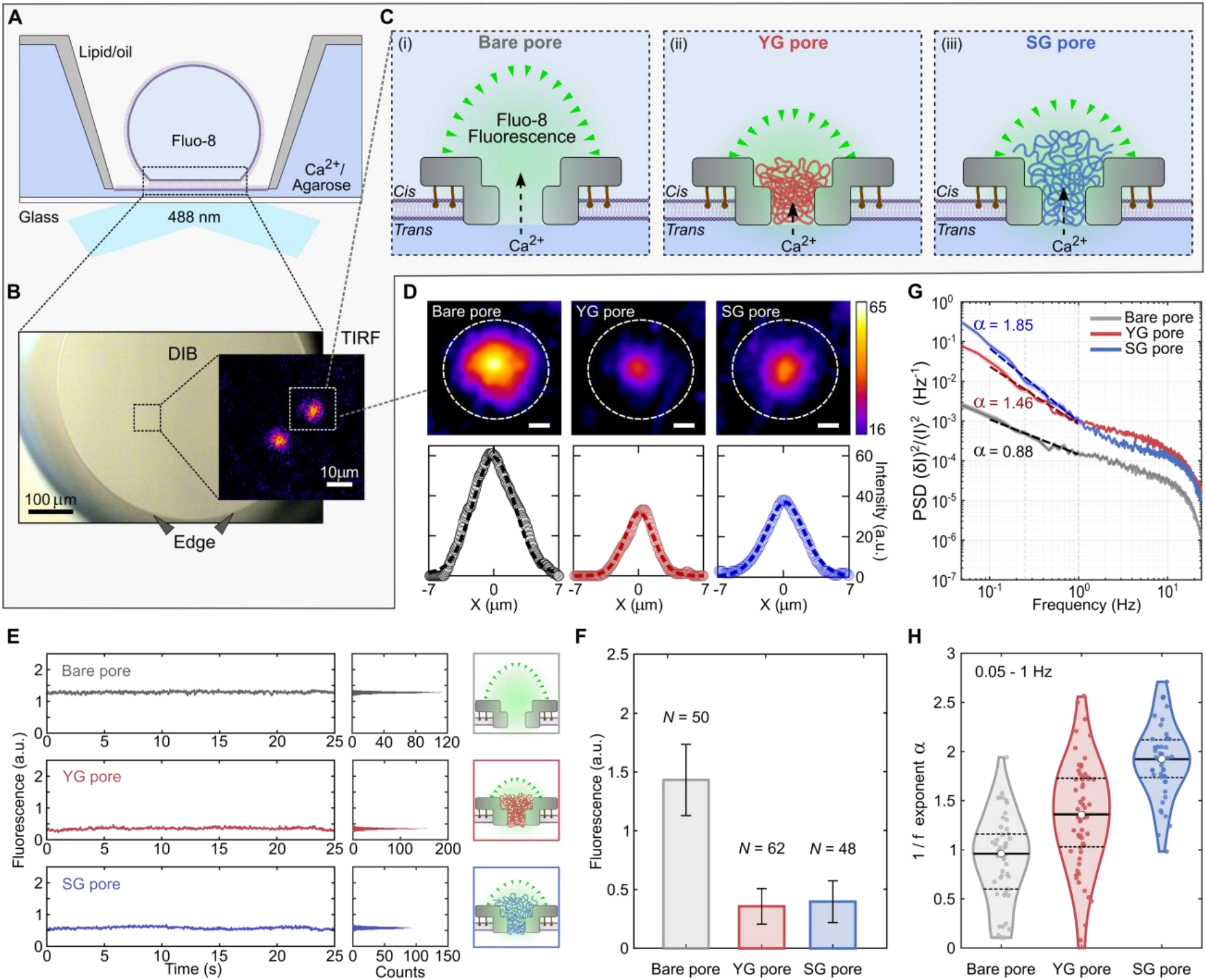
Single-pore optical readout of biomimetic peroxisomal pores. (**A**) Droplet interface bilayer (DIB)-based single-pore optical assay for detection of Ca^2+^ flux through biomimetic peroxisomal pores that are reconstituted into the DIB. (**B**) Hoffman modulation contrast image of a DIB, and an enlarged TIRF image of a selected membrane region showing the fluorescence signals from individual biomimetic peroxisomal pores under 488nm excitation. (**C**) Schematic representation of bare, YG, and SG pores reconstituted into DIBs for single-pore optical monitoring of a Ca^2+^ flux through individual pores. (**D**) Representative TIRF images of individual bare, YG, and SG pores reconstituted into DIBs, with corresponding fluorescence intensity profiles and Gaussian-Lorentzian fits. Scale bars, 2 µm. (**E**) Representative single-pore fluorescence traces and corresponding intensity distributions of these traces for bare, YG, and SG pores. (**F**) Quantification of the average fluorescence intensities from individual bare, YG, and SG pores: 1.43 ± 0.30 (bare), 0.36 ± 0.15 (YG) and 0.39 ± 0.18 (SG) (mean ± SD; Fig. 2F). (**G**) Mean power spectral density (PSD) of normalized fluorescence traces for bare, YG, and SG pores. *α* values denote the exponents of fits of 1/f^α^ to the low-frequency (<1Hz) data. (**H**) Distribution of *α* values. Data in F-H panels were obtained from 50 bare pores, 62 YG pores, and 48 SG pores.

TIRF images of individual bare, YG, and SG pores revealed distinct fluorescence intensity profiles (Fig. 2D), which were quantified by two-dimensional Gaussian–Lorentzian fitting (*37*). Fluorescence traces were stable over time for all three constructs (Fig. 2E; Fig. S11A-F; Movie S1). Quantification of the fluorescence intensity showed that the YG and SG pores were 72% and 75% dimmer than bare pores, respectively (Fig. 2F), consistent with the filling of the nanopores with peroxins that partially blocked the Ca^2+^ ion flux (*22*).

The Pex13YG- and Pex13SG-coated pores exhibited stronger noise in the fluorescence signals than bare pores, further distinguishing the three constructs. Averaged power spectral density (PSD) spectra of the normalized fluorescence traces revealed distinct fluctuation profiles for bare, YG, and SG pores (Fig. 2G; Fig. S11G-I). At low frequencies (<1 Hz), the PSD of the SG pores was approximately two orders of magnitude higher than for bare pores, while that of the YG pores was slightly less enhanced. The PSD displayed a 1/f^α^ behavior, with *α* values increasing from 1.0 for bare pores to 1.4 for YG and 2.0 for SG pores (Fig. 2H). We attribute the increased noise magnitude to slow re-arrangements of the grafted peroxin meshwork, on timescales comparable to those seen in FG barriers of nuclear pore complexes (*38*).

## Real-time imaging of Pex5-cargo entry into biomimetic peroxisomal pores

Next, we resolved individual Pex5–cargo entry events at a single peroxisome pore in real time, with the Pex13YG barrier at a defined geometry and stoichiometry, which allowed to address multiple key questions such as whether a Pex13YG barrier discriminates between the Pex5 receptor and cargo alone; whether Pex5 entry requires bound cargo; and at what timescale these entry processes occur – resolving all of this at the single-molecule scale. We first studied Pex5 bound to a folded model cargo, mCherry-SKL. Notably, it carries the peroxisomal targeting signal 1 (the Ser-Lys-Leu (SKL) tripeptide (*39*)) which binds to the TPR domain of Pex5 (*8*). Upon introducing these Pex5-cargo complexes into the *cis* compartment of the DIBs with YG pores, we monitored the real-time ion flux through individual pores (Fig. 3A, bottom left).

**Fig. 3.**
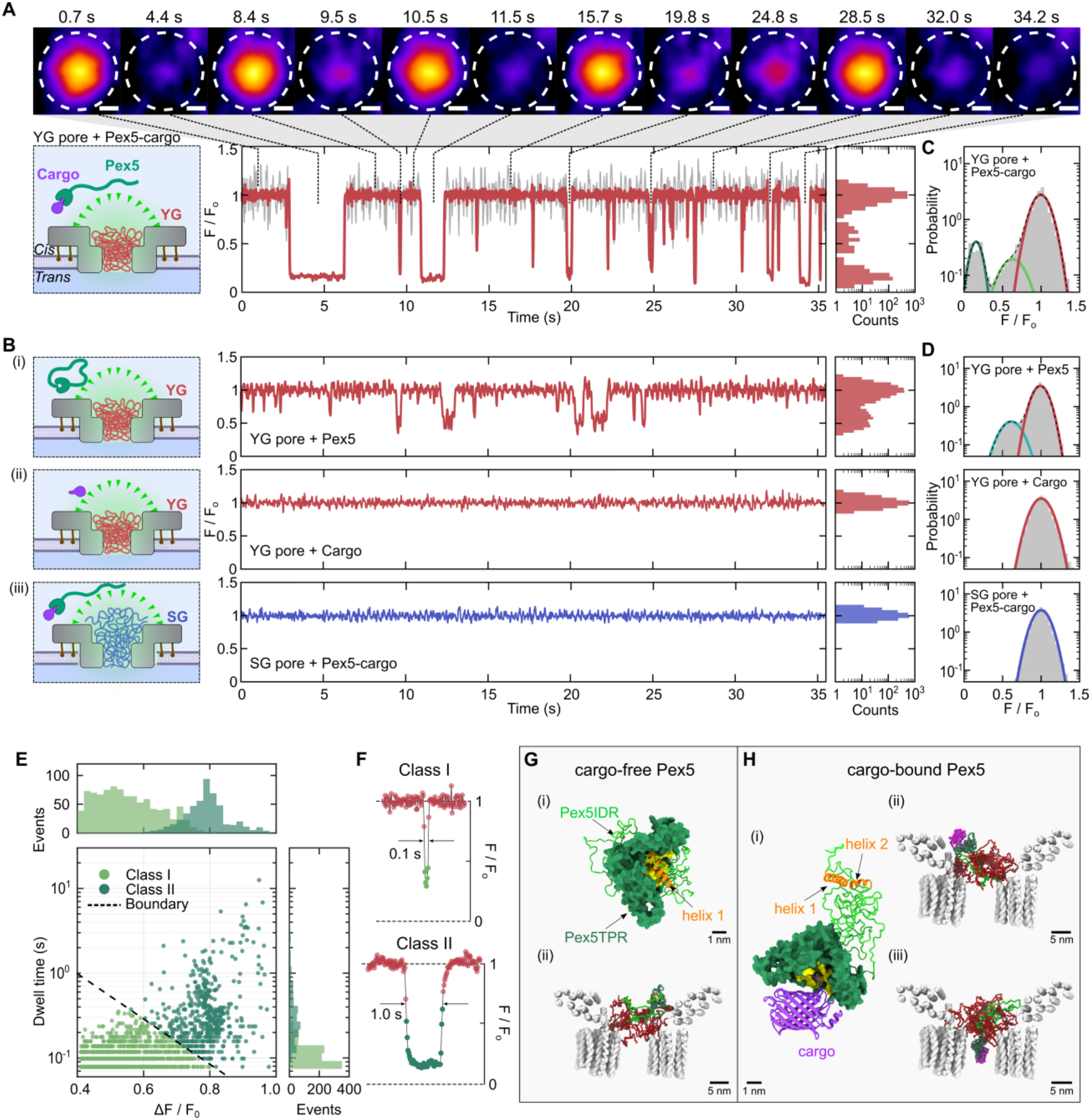
Real-time imaging of Pex5-cargo entry into biomimetic peroxisomal pores. (**A**) Representative time-lapse TIRF images of individual Pex5-cargo entries into a single YG pore (top), with the corresponding normalized fluorescence trace and intensity distribution (bottom right). A clear blinking is observed, as Pex5-cargo inserts into the Pex13-YG barrier, which causes 0.1-2 s transient strong reductions in fluorescence intensity. Scale bars, 2 µm. (**B**) Similar representative normalized fluorescence traces and corresponding intensity distributions for (i) YG pores exposed to cargo-free Pex5, (ii) YG pores exposed to cargo alone, and (iii) SG pores exposed to Pex5–cargo. (**C-D**) Probability density distributions of normalized fluorescence intensities, with Gaussian mixture model (GMM) fits. Green curves represent the blockade states, whereas red and blue curves represent the baseline states for YG and SG pores, respectively. (**E**) Scatter plot of individual Pex5-cargo entry events for 1 YG pore, revealing two distinct kinetic populations distinguished by their normalized blockade amplitude (*ΔF/F*_*o*_) and dwell times (*τ*): Class I, which are shallow and short-lived events, and Class II, which are deep and long-lived events. Dashed line marks the boundary separating the two classes identified by k-means clustering. Histograms show the distribution of *ΔF/F*_*o*_) and *τ*. (**F**) Two typical events from Class I and II. (**G**) MD simulations of cargo-free Pex5. (i) All-atom representation of cargo-free Pex5 in an autoinhibitory state where helix 1 of the Pex5IDR is bound to the Pex5TPR domain (helix 2 is shown in Fig. S18). Pex5IDR is denoted in light green; Pex5TPR in dark green; and the cargo-binding area in yellow. (ii) Representative MD snapshots showing the cargo-free Pex5TPR domain hovering above the Pex13YG barrier. (**H**) MD simulations of cargo-bound Pex5. (i) All-atom structural representation of cargo-bound Pex5 where the autoinhibition was released. The mCherry-SKL cargo is denoted in purple. (ii-iii) Representative MD snapshots showing the cargo-bound Pex5TPR domain above (ii) and below (iii) the Pex13YG barrier. Unless otherwise indicated, the experimental data in this figure were obtained from N = 75 independent YG pores with Pex5–cargo, 42 independent YG pores with cargo-free Pex5, 59 independent YG pores with cargo alone, and 41 independent SG pores with Pex5–cargo.

Strikingly, time-lapse TIRF imaging revealed pronounced sudden transient decreases in the fluorescence at the YG pore upon exposure to the Pex5–cargo (Fig. 3A, top; Movie S2), where the fluorescence intensity was temporarily (for ~0.1 sec to a few seconds) reduced by up to ~80% (Fig. 3A, bottom right, 3C; Fig. S12). We attribute these events to individual Pex5–cargo complexes that enter the YG pore. Measurements of cargo-free Pex5 showed similar, albeit less pronounced, fluorescence reduction events (Fig. 3B(i), 3D; Fig. S13A-B; Movie S3), which occurred at comparable rates (Fig. S14). By contrast, administering only the mCherry–SKL cargo produced no interaction events (Fig. 3B(ii), 3D; Fig. S13C-D; Movie S3), showing that cargo proteins cannot enter YG pores on their own but need Pex5 for their entry. When YG pores were replaced by the tyrosine-to-serine-substituted SG pores, no blockades were observed when Pex5–cargo was administered (Fig. 3B(iii), 3D; Fig. S13E-F; Movie S3), indicating that aromatic interactions between the tyrosines and Pex5-cargo are critical for entry into the barrier. The data demonstrate selective import of cargo proteins mediated by the Pex5 receptor.

Pex5-cargo entry events at YG pores were quantitatively characterized by their normalized blockade amplitude *ΔF/F*_*o*_ and dwell time *τ*. Figure 3E shows a scatter plot of individual Pex5-cargo entry events for a YG pore, revealing two distinct kinetic populations. K-means clustering based on *ΔF/F*_*o*_ and *τ* separated the events into two populations, which we designate as Class I and Class II (Fig. 3E-F; Fig. S12). Class I events were shallower (*ΔF/F*_*o*_ = 0.5 ± 0.1; mean ± SD) and shorter lived *τ* = 0.10 s (median; 5th–95th percentile 0.1 – 0.2 s); Class II events were deeper (*ΔF/F*_*o*_ = 0.8 ± 0.1; mean ± SD) and longer lived *τ* = 0.3 s (median; 5th–95th percentile 0.1 – 2.0 s). Long-lived events occurred only among the deeper blockades. In contrast to the two populations observed for cargo-bound Pex5, cargo-free Pex5 exhibited a single population of systematically shallower blockades, *ΔF/F*_*o*_ = 0.4 ± 0.1 (mean ± SD, Fig. S15).

To understand the molecular basis of all these events, we performed MD simulations of Pex5 at the Pex13YG barrier, with and without bound cargo (Fig. 3G-H; Figs. S18-22). In both cases, the N-terminal intrinsically disordered region of Pex5 (Pex5IDR) was found to insert into the YG barrier, mainly through interactions between its aromatic WxxxF/Y motifs and the tyrosine–glycine repeats of the Pex13YG barrier (Fig. S20A). Without cargo, helices 1 and 2 in the Pex5IDR remained associated with the globular TPR domain of Pex5 (Fig. 3G(i); Fig. S18), indicating a striking autoinhibitory state — consistent with a self-regulatory interaction that was suggested but not previously demonstrated through experiments or simulations (*9, 18, 40*). Due to this autoinhibitory bound state, the TPR domain of the cargo-free Pex5 stayed above the barrier (Fig. 3G(ii); Fig. S21B, S21D; Movie S4), accounting for the single shallow blockade state observed experimentally for cargo-free Pex5 (Fig. 3B-C; Fig. S13A-B, S15B). With cargo bound, however, helices 1 and 2 of Pex5IDR detached from the Pex5TPR domain (Fig. 3H(i)), and the simulations captured two distinct conformations (Fig. 3H(ii-iii); Fig. S21C, S21E; Movie S5): one in which the cargo-loaded TPR domain remained above the barrier (Fig. 3H(ii)), and one in which the cargo and TPR passed through the YG barrier into the channel lumen (Fig. 3H(iii)). These two positions will occlude the Ca^2+^ flux to significantly different extents, providing a structural basis for the two blockade depths observed in the fluorescence traces. Moreover, the MD simulations showed no insertion of the Pex5IDR into the SG barrier (with or without cargo), consistent with the absence of events at SG pores in the experiments (Fig. 3B(iii), 3D; Fig. S13E-F, S20B, S22; Movie S6-7).

Taken together, these results provide clear support for a selective YG barrier of defined composition, where Pex5 can enter the YG peroxisome pore, whereas cargo proteins alone cannot. Moreover, cargo binding to Pex5 facilitates the actual protein import into peroxisomes through the Pex13 barrier.

## Discussion

Our experiments probed – at the level of single molecules – the entry of Pex5 receptors into a 11-nm-diameter biomimetic peroxisomal pore carrying 12 Pex13YG copies. The data demonstrated that the Pex13YG forms a selective barrier as receptors entered the barrier with or without bound cargo, whereas cargo alone did not, and pores grafted with a hydrophilic tyrosine-to-serine SG variant yielded no such entry events. Selectivity was thus established already in this minimalistic model system, without any other part of Pex13 and other peroxins of the import machinery (*9*). Importantly, the twelve copies at the 11-nm nanopore create a YG meshwork in the density range estimated for an effective barrier *in vivo* (≥200 mg/mL; Fig. 1I), a regime that could not be realized with bulk hydrogels (*14*).

Our results indicate that cargo loading of Pex5 is critical for the penetration through the Pex13YG barrier. Although the Pex5IDR entered the barrier both with and without cargo, cargo-free Pex5 produced only shallow blockades (*ΔF/F*_*o*_ = 0.4 ± 0.1; Fig. 3D; Fig. S15B), consistent with the MD simulations in which the Pex5TPR domain could not traverse the YG barrier (Fig. 3G(ii); Fig. S21B, S21D; Movie S4). The presence of cargo released Pex5 from its autoinhibitory state (Fig. 3H(i)) as the peroxisomal targeting signal 1 motif of the cargo occupied the binding pocket of the Pex5TPR domain, displacing helix 1 of the Pex5IDR. This allowed the cargo-bound Pex5TPR domain to penetrate through the YG barrier, producing deeper blockades (*ΔF/F*_*o*_ = 0.8 ± 0.1; Fig. 3H(ii-iii); Fig. S12, S21C, S21E; Movie S5). Our single-molecule data explain the puzzling observation that cargo is required for Pex5 to engage with the peroxisomal membrane, where it acquired a protease-protected transmembrane topology (*41*). Our results indicate that cargo loading changes the molecular conformation of Pex5 and determines the penetration depth of Pex5-cargo, rather than being a prerequisite for Pex5 initial entry.

We also uncovered the kinetics of protein entry into peroxisomes, as we observed that Pex5-cargo complexes resided within the Pex13YG barrier for 0.1 to 2 seconds. While no *in vivo* data are available, this perhaps surprisingly long timescale fits the permeation rate of ~16 nm/s measured in bulk hydrogels (*14*) which would allow cargo to traverse the 4-8 nm yeast peroxisomal membrane (*42*) in under a second. The contrast with the nuclear pore is instructive here, since the peroxisomal YG barrier resembles the FG meshwork within NPCs which is traversed by nuclear transport receptors (NTRs) with their cargo proteins. NTRs interact with the FG barrier on the 1-10 millisecond timescales (*43, 44*), whereas the cargo-Pex5 residence times we measured at a YG barrier are about two orders of magnitude longer. Multiple factors may account for this: (i) the aromatic residues of YG domains are more closely spaced than those of FG domains, with Pex13YG carrying 1 YG motif approximately every 5 residues (*14, 18*) compared with 1 FG motif every 12–20 residues in nucleoporins (*45, 46*); and (ii) peroxisomal receptors engage the barrier through their long linear disordered segment rather than through the compact folded surface of NTRs (*47*). Both factors will increase the number of simultaneous contacts and hence prolong the dwell time within the YG barrier. Indeed, our data provide the first estimates for residence times at the level of individual receptor-cargo complexes.

Remarkably, Pex5 entry into the barrier was observed in the absence of Pex14, demonstrating that Pex5–Pex13 interactions alone are sufficient to support entry in our minimalistic model system. This does not exclude additional roles for Pex14 in the physiological import machinery as the IDR of Pex14 at the cytosolic interface may contribute to recruiting Pex5 to the membrane (*48*), while its N-terminal domain has been suggested to bias translocation across the barrier (*11, 13, 14, 49*) and possibly promote cargo release from the Pex5-cargo complex (*50*). Our approach enables to test these hypotheses in future work, because other molecules (e.g., the Pex14 IDR or N-terminal domain) can additionally be grafted onto the same DNA origami scaffold at defined copy number and position. More broadly, our single-molecule biomimetic approach offers a route to dissect how individual peroxins and their interactions contribute to cargo-receptor transport across the peroxisomal membrane, thus elucidating the molecular mechanism of import of folded proteins into peroxisomes.

## Acknowledgments

We thank R. Ravindran and S. Michnick (Université de Montréal) for providing plasmids encoding all Pex13, Pex5, and mCherry-SKL constructs; B.T. Analikwu, A. van den Berg, A. Katan, A.N. Maleki, A. Zoumaro-Djayoon for technical support; B.T. Analikwu, A. Barth, W. Chen, X. Chen, X. Dai, N. Klughammer, M. van Ruiten, V. Rukes, J. van der Torre for discussions; SOLEIL synchrotron for provision of synchrotron radiation facilities (proposal number 20260607); and Aurélien Thureau for assistance in using the SWING beamline. We used Claude (Opus 5.5; Anthropic) for language editing of the manuscript and supplementary materials. All AI-edited text was reviewed and revised by the authors.

## Author contributions

C.D. and S.W. conceived the project. S.W. prepared the nanopore samples, designed and performed all imaging experiments, wrote MATLAB scripts for data analysis, and analyzed the data. E.B. designed the DNA origami structure. J.R., V.A. and P.O. performed the MD simulations. E.S. purified the proteins. J.K. wrote the MATLAB code for image background correction and developed the data analysis with S.W. M. N. performed SAXS experiments, with input from D.M. Y.Y. assisted with the TEM experiments and carried out the 2D classification. S.W. and C.D. interpreted results. S.W. wrote the manuscript with input from all authors. C.D. supervised the project.

## Data and materials availability

All data and custom code used in this paper are available from the corresponding author upon reasonable request.

