## Supplementary Materials for "Real-time imaging of single receptor–cargo entry into a biomimetic peroxisomal pore"

Corresponding author: c.dekker@tudelft.nl


This PDF file includes:

- Materials and Methods
- Figures S1 to S22
- Movies S1 to S7
- Tables S1 to S4
- References

### Materials and Methods

#### DNA origami nanopore design

DNA origami nanostructures were designed with cadnano (*1*). The scaffold was 8064 nucleotides long.

#### Assembly and purification of DNA origami nanopores

The folding reaction contained p8064 scaffold (see Scaffold sequence; tilibit nanosystems GmbH) at a final concentration of 40 nM, oligonucleotides (Table S1; Integrated DNA Technologies) at 200 nM each, and 1x folding buffer (FoB; 10 mM Tris-HCl pH 7.5, 1 mM EDTA, 5 mM NaCl) with 25 mM $MgCl_2$. The reaction was heated at 65 °C for 15 min, then cooled by a temperature ramp from 60 °C to 20 °C at 1 °C per hour in a thermocycler (Bio-rad).

Excess oligonucleotides were removed via ultrafiltration (*2*) using Amicon Ultra 0.5 mL 100 kDa Ultracel filters and 1x FoB buffer with 10 mM $MgCl_2$. All the centrifugation steps were performed at room temperature (RT), at 10,000 g for 3 min. First, 500 µL buffer was centrifuged to equilibrate the filter. After discarding the permeate, 50–100 µL of sample was added, topped up to 500 µL with buffer, and centrifuged. The permeate was discarded, 450 µL buffer was added, and the sample was centrifuged again; this washing step was repeated five times in total. To recover the purified sample, the filter insert was placed upside down in a new tube and centrifuged for 5 min. Purified DNA origami nanopores were stored at 4 °C until further sample preparation.

#### Negative-stain transmission electron microscopy

A carbon Formvar grid (Electron Microscopy Sciences) was glow-discharged (1 min, 45 mA) before use. DNA origami nanopore (5 µL, ~10 nM in 1xFoB buffer with 10 mM $MgCl_2$) was pipetted onto the grid and incubated for 20 s, and excess sample was blotted with a filter paper. A 5 µL droplet of stain solution (2% uranyl acetate) was pipetted onto the grid, incubated for 20 s, and blotted away. The grid was left to dry in air for at least 10 min before imaging. Micrographs were acquired on a JEM-3200FSC transmission electron microscope (JEOL) operated at 120 kV, using SerialEM and a Gatan camera, recorded at a nominal magnification of 30,000×, corresponding to a calibrated pixel size of 3.868 Å at the specimen level. Particles were picked automatically and extracted in Scipion with a box size of 360 × 360 pixels (139.2 × 139.2 nm) (*3, 4*). The extracted particles were downsampled by a factor of 2 to 180 × 180 pixels (7.736 Å/pixel) and subjected to reference-free 2D classification.

#### Expression and purification of proteins

Saccharomyces cerevisiae Pex5, Pex13IDR(wt) and Pex13IDR(S15) were expressed as C-terminal GST fusion proteins in Escherichia coli T7 Express cells (New England Biolabs) from plasmids kindly provided by Stephen Michnick (Table S2; Université de Montréal), and purified essentially as described (PMID 37165185) with the following minor modifications. Cells were grown in shake flasks at 30°C on TB medium supplemented with 100 µg/ml ampicillin, induction was induced at OD600~0.8 with 0.6 mM IPTG, and growth was continued for four hours. Cells were harvested by centrifugation, washed with PBS, resuspended in lysis buffer (20 mM Tris pH 7.5, 0.2 mM EDTA, 1 M NaCl, 0.05 mM TCEP) and lysed by a cell disruptor (Constant Systems) at 20 kpsi. Following centrifugation for 30 minutes at 40.000 rpm in a Ti45 rotor (Beckman Coulter), the proteins were purified using Glutathione Superflow Agarose (Pierce 13434199), TEV-mediated tag removal, ion exchange chromatography, and finally size exclusion chromatography in 20 mM Tris-HCl pH 7.5, 500 mM NaCl, 0.05 mM TCEP using a Superdex S200 column mounted in an ÄKTA pure 25 system (Cytiva). The cargo protein His6-mCherry-SKL was also expressed and purified similarly (PMID 37165185), but induction was continued overnight at 18°C, HisPur NiNTA resin (Thermo Fisher 10038124) was used for affinity purification and the hexahistidine tag was not removed.

#### Fluorescent labeling of Pex13YG

Atto643 NHS ester (ATTO-tec GmbH) was dissolved in anhydrous DMSO inside a glove box to a final concentration of 10 mM. To selectively label the N-terminal amine (*5*), Pex13YG in phosphate buffer pH 6.5 (Thermo Fisher Scientific) was reacted with Atto643 NHS ester at a 1:5 protein-to-dye molar ratio; the dye was added to the protein inside the glove box. The reaction was incubated for 2 h at 25 °C, followed by 14 h at 4 °C. Unreacted NHS ester was then quenched by adding Tris-HCl (pH 7.5) at a 10-fold molar excess over the initial amount of Atto643 NHS ester, and free dye was removed by size-exclusion chromatography on a Superdex 200 column.

#### LC–MS characterization of fluorescent labelling

Protein bands of interest were excised from polyacrylamide gels and cut into approximately 1 $mm^2$ pieces. The gel pieces were washed with 25 mM ammonium bicarbonate ($NH_4HCO_3$) buffer and subsequently dehydrated with 100% acetonitrile (ACN). The washing and dehydration steps were repeated to remove Coomassie staining and residual contaminants. The gel pieces were then reduced with 10 mM dithiothreitol (DTT) in 25 mM $NH_4HCO_3$ for 30 min at 56 °C and subsequently dehydrated with 100% acetonitrile (ACN). Following reduction, the gel pieces were alkylated with 55 mM iodoacetamide (IAA) in 25 mM $NH_4HCO_3$ for 20 min at room temperature in the dark. The gel pieces were subsequently washed with 25 mM $NH_4HCO_3$ and dehydrated with 100% ACN before being dried briefly in a SpeedVac. For enzymatic digestion, the dried gel pieces were rehydrated with 5 ng/µL sequencing-grade trypsin in 25 mM $NH_4HCO_3$ and incubated on ice for 45–60 min. The samples were then incubated overnight at 37 °C for protein digestion. Following digestion, the supernatant containing the generated peptides was collected and acidified with 5% formic acid (FA) to approximately pH 5 to quench the enzymatic reaction. The resulting peptide extracts were either directly subjected to mass spectrometric analysis or stored at −20 °C until further analysis.

LC–MS analysis was performed using an Agilent LC/MS system consisting of a high-pressure liquid chromatography set-up, coupled to a triple-quadrupole (QQQ) mass spectrometer (G6460C) equipped with a standard electrospray ionization (ESI) source. Both systems were operated through MassHunter data acquisition software (version 10.1). The peptides were delivered to a CSH C18 guard-column and a CSH C18 column (Waters) (2.1 mm by 50 mm, 1.7-µm pore size) at 40°C with a flow rate of 0.5 mL/min using the following binary gradient: 5% B (ACN, 25mM FA), ramp to 25% B in 3 min and to 100%B in 4 min, followed by a 2 min hold at 100% B, 1 min ramp back to 5% B and 5min re-equilibration (A, Milli Q, 25mM FA). Next, peptides were eluted from the column, and the eluent was sprayed into the mass spectrometer operated in data-dependent mode, as in single ion monitoring (SIM) mode.

The mass spectrometer was operated in positive mode and in selected ion monitoring (SIM) mode. SIM acquisition windows were defined according to the retention times of the corresponding analytes to maximize detection sensitivity while minimizing the number of monitored ions at each time point. The source and MS parameters were set as follows: capillary voltage, 2500V; gas temperature350 °C; gas flow 13L/min and the nebulizer, 60 psi, fragmentor, 135V and the dwell time, 200ms; positive mode

#### Functionalization of DNA origami nanopores with proteins

To functionalize the anti-handle oligonucleotide, we used the same protocol as previously reported (*6*). Lyophilised amine-functionalized oligonucleotides (Table S3; Integrated DNA Technologies) were resuspended in dd$H_2O$ to a stock concentration of 1 mM. To ensure complete dissolution, oligonucleotides were incubated at 30°C with shaking at 400 rpm for 30 min, followed by a second incubation at 45°C and 700 rpm for 30 min. The concentration was verified by UV absorbance on a NanoDrop spectrophotometer. The heterobifunctional crosslinker Sulfo-SMCC (sulfosuccinimidyl-4-(N-maleimidomethyl) cyclo-hexane-1-carboxylate, ThermoFisher Scientific) was equilibrated to RT before use and dissolved in dd$H_2O$ to 9 mM. Conjugation was performed in 100 mM HEPES buffer (pH 7.5) at RT for 2 h, using a 10-fold molar excess of Sulfo-SMCC over the amine-oligonucleotide. Unreacted NHS-ester groups were then quenched with Tris buffer at a 10-fold molar excess over Sulfo-SMCC for 10 min at RT. The maleimide-functionalized oligonucleotide was immediately purified by ethanol precipitation to remove excess crosslinker and reaction byproducts. Briefly, 3 M sodium acetate was added in 1/10 of total reaction volume, followed by addition of two volumes of ice-cold ethanol (100%, reaction grade, pre-cooled at −20°C for at least 30 min). The mixture was incubated at −20°C for 30 min to allow precipitation, then centrifuged at 16,100 g and 4°C for 45 minutes. The supernatant was carefully removed with a pipette and the pellet washed once with ice-cold 70% ethanol (volume equivalent to the original reaction volume). After removal of the wash supernatant, the pellet was dried in a desiccator at 30°C for approximately 20 min or until the ethanol had fully evaporated.

For conjugation to the protein of interest, the dried oligonucleotide pellet was resuspended directly in the protein solution; stoichiometric calculations assumed complete recovery of the oligonucleotide in the pellet. The reaction was carried out at RT for 2 h at 400 rpm, followed by two days at 4°C, and the product was purified by gel filtration on a Superdex 75 column in 20 mM Tris-HCl pH 7.5, 500 mM NaCl. Purified protein-oligonucleotide conjugates were analysed by denaturing 10% urea-PAGE in 1× TBE (pre-run at 12 mA for 30 min, then 6 mA for 45 min) and stained with 3× GelRed for 30 min.

Purified protein-oligonucleotide conjugates were then added at 2-fold molar excess over the origami binding sites (12 per nanopore), with $MgCl_2$ added to 10 mM, and incubated for one day at RT followed by one day at 4 °C. The protein grafted DNA origami nanopores were analysed by 1% agarose gel electrophoresis at 90 V for 150 min in 0.5× TBE containing 10 mM $MgCl_2$ in an ice bath.

#### Determination of Pex13YG grafting stoichiometry by photobleaching

Unpurified Atto643–Pex13YG-grafted nanopores were purified by a 1% agarose gel in 0.5× TBE containing 10 mM $MgCl_2$, run at 90 V for 150 min in an ice bath. The band of interest was cut out with a blade and placed in a 0.5 mL Eppendorf tube whose bottom had been punched a hole with a needle, which was in turn placed inside a 1.5 mL Eppendorf tube. Centrifugation at 16,000 × g for 1 min forced the gel through the hole, breaking it into small fragments. These were transferred to a Spin-X centrifuge tube filter (0.22 µm cellulose acetate, Costar), and the sample was recovered in the flow-through after centrifugation at 13,000 × g for 1 min.

Purified sample (10 µL) was pipetted onto a glass slide cleaned with ethanol and deionized water, covered with a coverslip, and mounted on the sample holder. Images were acquired on a Nikon Ti-E microscope equipped with the perfect focus system (Nikon), a Plan Apo 100×1.45 NA TIRF oil-immersion objective (Nikon), an iLas2 ring TIRF module (Roper Scientific), and an Evolve 512 EMCCD camera (Roper Scientific). The sample was illuminated at 642 nm (100 mW) lasers through a quad-band filter set containing a ZT405/488/561/640rpc dichroic mirror and a ZET405/488/561/640m emission filter (Chroma). Acquisition was controlled with MetaMorph 7.8 software (Molecular Devices). With an additional 1.5× magnification lens, the final pixel size was 0.107 µm. The TIRF angle was 60° and the exposure time 100 ms.

Grafting stoichiometry was estimated using the spot number and intensity correlation (SONIC) approach (*7*), which relates the kinetics of spot disappearance to the decay of total fluorescence and does not require counting individual photobleaching steps. Intensity traces of individual nanopores were extracted from the recorded TIRF stacks in Fiji and analyzed with custom Python scripts. For each trace, the mean intensity of the final five frames was subtracted as a baseline, and the frame at which the spot disappeared ($t_{bleached}$) was determined manually by inspecting each trace. The fraction of pores still fluorescent at frame t, $N(t)$, was obtained by counting how many had not yet disappeared by that frame, divided by the total number of pores. In parallel, the background-corrected traces of all pores were summed and normalized to the first frame, giving the ensemble intensity decay $I(t)/I(0)$.

For a pore carrying $n$ grafted domains, each labelled with probability $p$, the probability that at least one fluorophore remains unbleached at time $t$ is

$$N_{model}(t) = \{1 - [1 - p * (I(t)/I(0))]^n\}/\{[1 - (1 - p)^n]\}$$

where the measured labelling efficiency $p = 0.65$, the grafting number $n$ was treated as a free parameter and fitted by minimizing the sum of squared deviations between $N_{model}(t)$ and the measured $N(t)$.

Uncertainty was estimated by bootstrapping. From the 88 measured bleaching times, a set of 88 values was drawn at random with replacement, the fraction of visible pores $N(t)$ was recomputed from this resampled set, and the grafting number $n$ was refitted. Repeating this 1,000 times gave a distribution of fitted values with a mean of 11.4, a standard deviation of 1.1, and a 95% confidence interval of 9.3–13.8.

#### Liquid AFM imaging of nanopores

AFM measurements were performed in liquid on a Bruker MultiMode AFM with a NanoScope V controller and NanoScope 9.2 software, using Bruker PeakForce-HIRS-F-B probes (nominal spring constant 0.12 N $m^{-1}$, nominal tip radius 1 nm). Imaging was carried out in PeakForce Tapping mode at a 4 kHz oscillation frequency, a peak force setpoint of ~150 pN, and peak force amplitude of 12 nm. ~5 nM nanopores were deposited on freshly cleaved mica surface in imaging buffer (10 mM Tris-HCl, 1 mM EDTA, 5 mM NaCl, 10 mM $MgCl_2$, 50 µM spermidine). After 5 min, the surface was rinsed three times with 200 µL imaging buffer without drying. Bare pores were imaged over 2 µm × 2 µm areas at 512 × 512 pixels and 0.78 Hz scanning speed; YG and SG pores over 0.5 µm × 0.5 µm areas at 384 × 384 pixels and 2.15 Hz scanning speed. All measurements were performed at room temperature.

#### Functionalization of DNA origami nanopores with cholesterol-modified oligonucleotides

Cholesterol oligonucleotides (Table S3; Integrated DNA Technologies) were heated to 50 °C for 15 min before use and added at 2x excess to each handle (31 handles) in 1xFoB with 10 mM $MgCl_2$ and 0.15 % oPOE, where the working concentration of nanopores was ~25 nM. The solution was incubated at 20 degrees for 12h and then directly used.

#### Droplet interface bilayers (DIBs) assay for single-molecule imaging

Droplet interface bilayer (DIB) membranes were prepared as previously described (*8*, *9*). Glass coverslips were sonicated for 30 min each in acetone, isopropanol, and 1 M KOH, rinsed several times with deionized water, and dried under a stream of nitrogen. Subsequently, the glass coverslips were subjected to plasma cleaning for 5 min. 70 µL of molten 0.75% (w/v) low melting agarose ($T_m$ < 65 °C, Sigma-Aldrich) was spin-coated at 4,000 rpm for 30 s onto the plasma-cleaned side of a glass coverslip (22 x22 mm). After assembly of the coverslip in a custom-built DIB device, the hydrogel film was hydrated with 3.25% (w/v) low melting agarose, 0.66 M $CaCl_2$ and 10 mM HEPES (pH 7.5) and covered with a lipid/oil solution containing 9 mg/mL 1,2-diphytanoyl-sn-glycero-3-phosphocholine (DPhPC, Avanti Polar Lipids, USA) and 1 mg/mL cholesterol (≥99%, Sigma-Aldrich) in a 1:1 (v/v) mixture oil of hexadecane and silicon oil (both Sigma-Aldrich). Aqueous droplets (~0.2 µL) containing 10 µM Fluo-8 potassium salt with a maximum excitation wavelength of 495 nm (AAT Bioquest), 1.6 mM EDTA, 10 mM HEPES (pH 7.5), 1.5 M KCl, ~25 nM nanopores were pipetted into the same lipid/oil solution in a separate tray. After 15 min of equilibration at RT, the droplets were transferred into the custom-built DIB device to form stable lipid bilayers between the droplet and the agarose hydrogel.

A home-built inverted total internal reflection fluorescence microscope was used to image DIB membranes under TIRF illumination using a 488 nm laser (Cobolt, MLD). Fluorescent emission from Fluo-8 was transmitted through a quad-band Filter (Di01, R405/488/543/635, Semrock), collected through a 100 × oil-immersion objective lens (Apochromat N.A. 1.49, Nikon), and recorded on an sCMOS camera (01-PROME-BSI-EXP, 2048 × 2048 pixels, Teledyne) for 40 s at 20 ms exposure time. The pixel size was 108 nm. Images were collected at 50 Hz sampling rate.

#### Image processing and background correction

TIRF image stacks were processed using a custom MATLAB pipeline (Fig. S9). Image sequences were read frame-by-frame using the Bio-Formats reader. To reduce frame-to-frame spatial jitter, each frame was averaged with the preceding frame. To reduce spatial noise, the resulting images were then downscaled by a factor of two using mean-intensity resampling and spatially smoothed using a 7-pixel window prior to further processing. Since the fluorescent ‘fountains’ were approximately 100 pixels in diameter, no undersampling would affect final results.

To compensate for temporal variations in overall fluorescence intensity, the mean pixel intensity of each processed frame was calculated. A reference intensity was defined as the mean intensity of the latter half of the image sequence, where in general the signal would be most stable, and a frame-specific correction factor was calculated as the ratio of the reference intensity to the mean intensity of each frame. Each frame was then multiplied by the corresponding correction factor to normalize global image intensity across the time series.

Spatial background inhomogeneity was subsequently corrected using a background image estimated from each frame by using a smoothing window large compared to the full field-of-view. The estimated background was normalized to its maximum intensity and used for flat-field correction by dividing the intensity-corrected image by the normalized background image. Following background flattening, a second background estimate was obtained from the flattened image: a single background level was determined as the median intensity of this background estimate and subtracted from the flattened image. Negative pixel values resulting from background subtraction were set to zero. This procedure left only the signal of interest and some minor background residues that would not contribute to the intensity traces.

The resulting images were converted to 16-bit unsigned integer format and saved as a multi-page TIFF stack for subsequent analysis.

#### Fluorescence-spot detection and tracking

Single-pore fluorescence was extracted from temporal-spatial background corrected TIFF stacks using custom MATLAB routines. For each pore, a square region of interest (ROI) of 88 × 88 pixels was cropped from every frame and read sequentially from the stack. In each frame, the intensity profile within the region of interest was fitted with a two-dimensional Gaussian–Lorentzian product (GLP) function (*10*), which interpolates between Gaussian and Lorentzian line shapes through a shape parameter and therefore accommodates the non-Gaussian tails of the Fluo-8 ‘plume’ (Fig. S10). A planar term was included to account for local illumination gradients, giving this expression

$$
\begin{aligned}
z\,(x,y) = b &+ k_x(x - x_0) + k_y(y - y_0) + A * \exp\left\{-4\ln 2\,(1-\eta) * \left[\frac{(x-x_0)^2 + (y-y_0)^2}{\sigma^2}\right]\right\} \\
&* \left\{1 + 4\eta * \left[\frac{(x-x_0)^2 + (y-y_0)^2}{\sigma^2}\right]\right\}^{-1}
\end{aligned}
$$

where $A$ is the amplitude, $\sigma$ the full width at half maximum (FWHM), $(x_0, y_0)$ the spot center, $b$ the local background, $k_x$ and $k_y$ the background tilt along each axis, and $\eta$ the Gaussian–Lorentzian mixing parameter ($\eta = 0$, pure Gaussian; $\eta = 1$, pure Lorentzian). The eight parameters were obtained by non-linear least-squares fitting (lsqcurvefit: least squares curve fitting, trust-region-reflective algorithm, tolerance $10^{-5}$), with the maximum amplitude of ROI, the center at its geometric midpoint, the background at the median intensity, $\sigma$ at 5 pixels, and $\eta$ at 0.5 as the initial parameters. The initial position was selected manually. Then, the fitted center of a frame was used as the starting position for the next, allowing the spot to be tracked through the stack. For each frame, the local background was subtracted from the data using the fitted parameters, and the background-corrected intensities of detected spots were summed over a 2 × FWHM region (Fig. S10)— to give the integrated single-pore intensity used in all subsequent analysis.

#### Detection and extraction of entry events

Fluorescence states were extracted from the integrated single-pore intensities (the background-corrected integral over the 2 × FWHM region, as described above) with custom MATLAB routines. Slow-frequency fluctuation in the open-pore level was corrected before event detection.

An initial open-state intensity was taken as the median of all points above a percentile of the trace chosen such to avoid the inclusion of blockade event-related intensity. These open state points were smoothed with a running median (0.4 s window) and linearly interpolated across the gaps left by blockades, giving a baseline value for every frame. Where the trace began or ended within a blockade, the nearest smoothed value was extended to the trace ends. The trace was then flattened by subtracting this baseline and adding back its median, giving a corrected trace with a constant open level $I_{open}$.

Blockades were identified in the corrected trace using a hysteresis criterion: a frame entered a blockade when its intensity fell below 60 – 70 % of $I_{open}$ (depending on the signal-to-noise ratio per condition), and the blockade ended only once the intensity rose above 80 % of $I_{open}$. Blockade duration was taken as the interval between the last open-state frame preceding the event and the first open-state frame following it. Blockade depth was taken relative to $I_{open}$: for events shorter than 0.4 s the minimum intensity within the event was used; for events longer than 0.4 s the median intensity was used to avoid single-frame noise dominating the depth of sustained blockades. The normalized blockade amplitude $\Delta F/F_o$ reported throughout is this depth divided by $I_{open}$.

#### Small-angle X-ray scattering

Small-angle X-ray scattering (SAXS) data were collected on the SWING beamline at the SOLEIL synchrotron (Saint-Aubin, France) at X-ray energy of 12 keV with an EIGER 4M detector at a sample-to-detector distance of 2.0 m, resulting in the scattering vector q of 0.004-0.55 $Å^{-1}$. Purified PEX13YG and PEX13SG proteins were measured in batch mode in 20 mM Tris-HCl pH 7.5, 500 mM NaCl, 50 µM TCEP. Prior to the measurements, protein solutions were shortly centrifuged to remove any large aggregates. 40 µL of each sample was injected by the automatic sample changer from vials into horizontal Ø1.5 mm quartz capillary. Both vials and the capillary were maintained at 10°C. A continuous flow mode was applied to the capillary to minimize the radiation damage. Samples were measured twice, each time with 40 data frames and exposure time of 1 second per frame. The matching buffer was measured before and after each sample.

2D data were reduced to 1D I(q) profiles on an absolute scale ($cm^{-1}$), averaged and buffer-subtracted using Foxtrot (*11*). All frames were manually inspected and ones with aberrant scattering were excluded from the averaging. Data analysis was performed in BioXTAS RAW software (*12*). Direct modelling with Guinier approximation was used to determine radius of gyration (Rg, Fig. S16A; Table S4), through linear fitting of ln I(q) vs. $q^2$. Guinier fits were chosen for sufficiently small angles, i.e. $qR_g \leqslant 1.3$. The real-space pair distance distribution function, P(r), with maximum dimension ($D_{max}$) was calculated by running GNOM program with Indirect Fourier Transform of the I(q) curves truncated to 0.4 $Å^{-1}$ (*13*) (Table S4). SAXS data and models were deposited in SASBDB under accession codes SASD346 (YG) and SASD356 (SG).

#### Coarse-grained and all-atom molecular dynamics (MD) simulations

All coarse-grained molecular dynamics (MD) simulations were performed using a modified version of the implicit-solvent 1BPA-2.1 model (*14*) for intrinsically disordered proteins (IDPs). The scaling factor α was increased from 0.15 to 0.24, and a uniform hydrophobic interaction parameter ($\epsilon_i$ = 3.5) was assigned to all π–π interactions between aromatic residues. These modifications were introduced to reproduce the experimentally determined radius of gyration of Pex13YG and Pex13SG (Fig. S16B, Fig. S17). The resulting modified force field is referred to as 1BPA-2.1p. Further details of the original force field are provided in (*14*). This sequence-specific model accounts for hydrophobic, electrostatic, cation–π, and π–π interactions and captures realistic backbone conformations (*15–17*). All simulations were performed at 295 K and a salt concentration of 150 mM using GROMACS (version 2019.4) (*18*). The stochastic dynamics integrator was used with a time step of 0.02 ps and an inverse friction coefficient of 50 ps.

The DNA origami structure was represented by a coarse-grained model in which each nucleotide was represented by a single bead with a diameter of 0.6 nm (Fig. S19). The DNA origami structure was kept fixed throughout the simulations and it interacted with the amino acids only through excluded-volume interactions. Pex13 chains were grown from the experimentally determined anchor points, extending vertically in the positive z-direction, perpendicular to the DNA origami anchor plane. The system was subsequently equilibrated for $5 \times 10^8$ steps. The final $1.25 \times 10^8$ steps of the simulations were used to calculate the Pex13 density maps shown in Fig. 1I-J. The final configurations of the equilibrated Pex13 pore simulations were used as starting configurations for the Pex5 simulations. Pex5, either cargo-free or bound to mCherry-SKL, was placed above the Pex13 mesh, far enough away so that no overlaps occurred. A cylindrical positional restraint was applied to Pex5 or Pex5-mCherry to prevent the proteins from diffusing away from the DNA origami. The cylinder had a radius of 19 nm and a height of 50 nm, centered on the anchor plane (z = 0 nm) and extending from −25 to +25 nm along the z-axis, thereby enclosing the DNA origami structure. The tertiary structure of Pex5 was obtained from all-atom simulations (see text below on all-atom simulations) and Pex5-mCherry from Alphafold3 (*19*). The structure of the TPR and mCherry were maintained fixed using elastic networks, with harmonic springs connecting amino acid pairs within a cutoff distance of 1.2 nm. A spring constant of 1000 kJ $mol^{-1}$ $nm^{-2}$ was used. The resulting systems were then simulated for $5 \times 10^8$ steps. For each condition, five independent replicas were performed for the YG system and three independent replicas for the SG system, for both cargo-free and cargo-bound Pex5. Convergence of the sampling was assessed by progressively increasing the fraction of randomly selected trajectory frames, starting from 0.1% of the total samples. At each sampling level, histograms of the center-of-mass position along the z-axis, relative to the center of mass of the Pex13 mesh (ΔZ), were generated and compared to evaluate the stability of the distributions. Convergence was considered achieved when further increases in the number of sampled frames no longer produced noticeable changes in the histogram profiles.

The interaction maps between Pex5 and Pex13YG/Pex13SG (Fig. S19) were calculated from the corresponding simulations using a distance cutoff of 0.7 nm between coarse-grained beads. To characterize the relative localization of cargo-free and cargo-bound Pex5 (Figs. S20 and S21), the center of mass (COM) of the TPR domain or mCherry-SKL cargo, respectively, was calculated relative to the COM of the Pex13 mesh in the YG or SG pore. The relative z-position was defined as the difference between the z-coordinate of the COM of the respective domain and that of the Pex13 mesh.

All-atom molecular dynamics (MD) simulations of PEX5 in explicit water were performed using the GROMACS simulation package, version 2025.6 (*20*), with the Amber99SB-disp force field and the corresponding a99SB-disp water model (*21*). The initial Pex5 structure was predicted using AlphaFold3 (*19*). The protein was placed at the center of a rhombic dodecahedral simulation box and solvated with water with a padding of 1 nm. $Na^+$ and $Cl^-$ ions were added by replacing water molecules to achieve a salt concentration of 150 mM. The resulting system was subjected to energy minimization using the steepest descent algorithm, followed by two consecutive equilibration simulations in the NVT and NPT ensembles for 1 ns each to stabilize the temperature and density of the system, respectively.

Newton’s equations of motion were integrated using the leap-frog algorithm with a time step of 2 fs. A cutoff distance of 1.0 nm was employed for short-range electrostatic and van der Waals interactions. Long-range electrostatic interactions were evaluated using the particle mesh Ewald (PME) method with a Fourier grid spacing of 0.125 nm, while long-range dispersion corrections were applied to both energy and pressure. The temperature was maintained at 300 K using the modified Berendsen (velocity-rescaling) thermostat (*22*)with a coupling time constant of 0.1 ps. For simulations in the NPT ensemble, the pressure was maintained at 1 bar using the Parrinello–Rahman barostat (*23*) with a coupling time constant of 1 ps. All bonds involving hydrogen atoms were constrained using the LINCS algorithm (*24*).

To ensure adequate conformational sampling and assess the reproducibility of the observed dynamics, three independent simulation replicas were performed in the NPT ensemble, each extending for at least 2 µs, resulting in a cumulative production simulation time of at least 6 µs. The contact map and the average structure are shown in Fig S18. For the calculation of contact maps, a contact is defined if an atom of residue X comes into a cutoff distance (=4 Å) of any atom of residue Y ($X \neq Y$). Hydrogen atoms are excluded while doing the contact analysis. In addition, contacts between residue i and i+1 until i+3 were excluded during the contact analysis. To assess convergence, contact maps were constructed using progressively increasing numbers of trajectory frames. The contact maps exhibited stable profiles upon increasing the number of sampled frames, indicating that the sampling was sufficient for the contact analysis. All details of the simulation setup and analysis are adapted from (*25*).

### SI figures

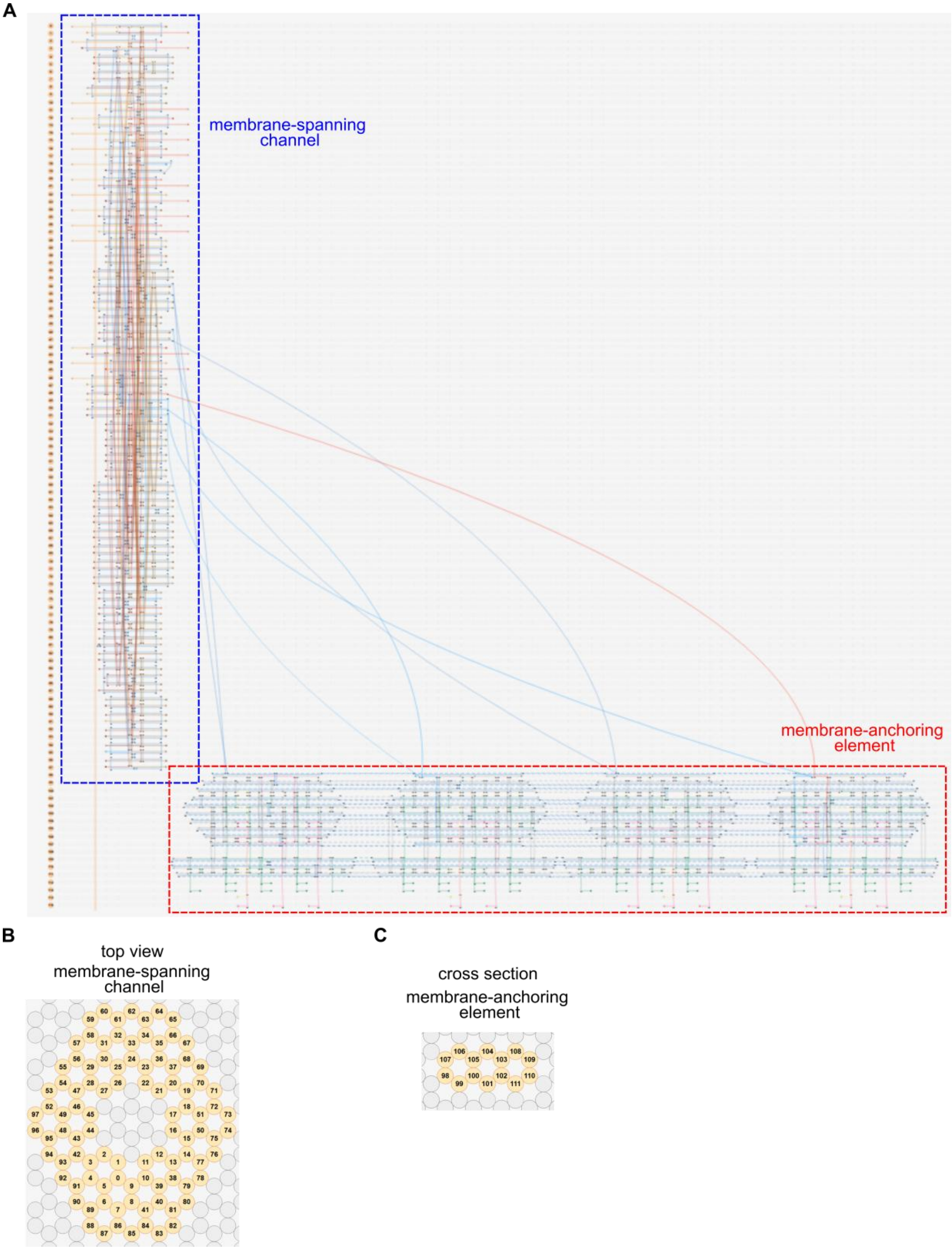


**Fig. S1 Design of the DNA origami nanopore.** (A) Cadnano design of full structure. (B) Top view of the membrane-spanning channel. (C) Cross-section of the membrane-anchoring element.

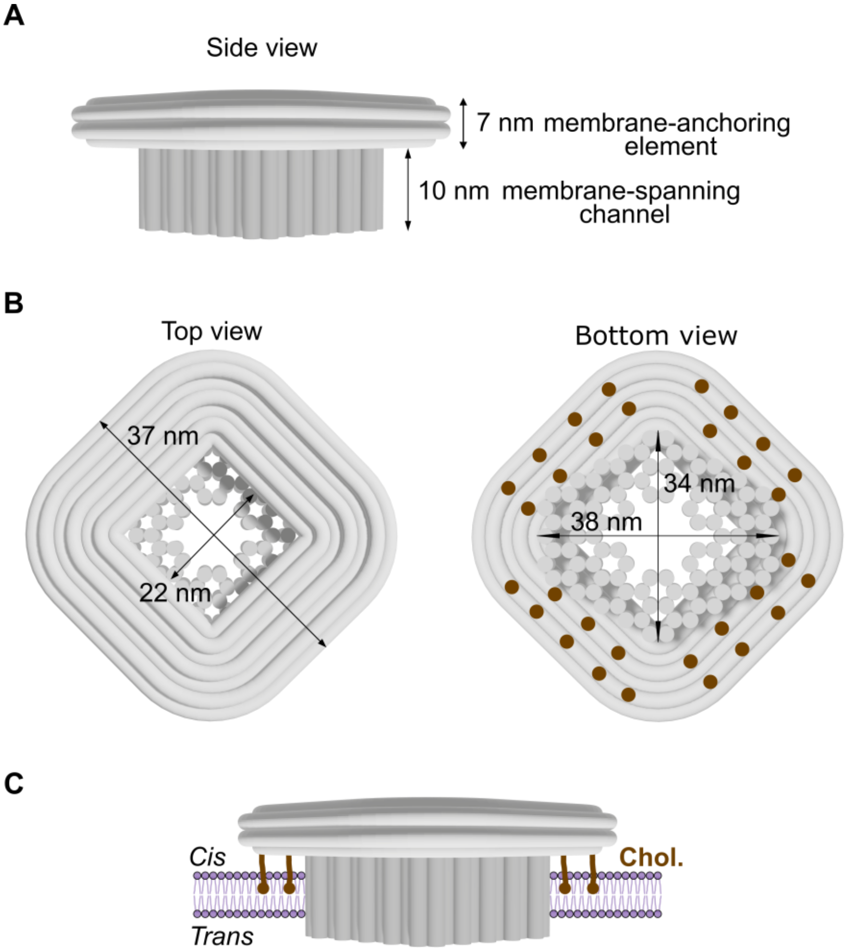


**Fig. S2. Origami design of the biomimetic pores.** (**A**) Schematic of the DNA origami nanopore, comprising the membrane-spanning channel and the membrane-anchoring element. (**B**) Dimensions of the designed DNA origami nanopore and positions of 31 cholesterol anchoring sites (brown dots). (**C**) DNA origami nanopore reconstituted into a lipid bilayer.

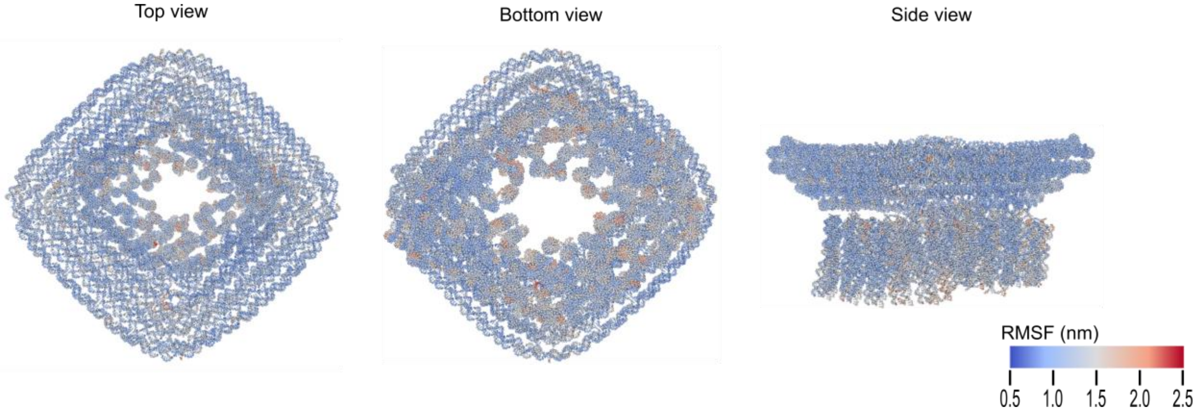


**Fig. S3. oxDNA simulation of the DNA origami nanopore** (*26–30*)**.** End point snapshot after 1 ms simulations. The structural stability of the nanopore was evaluated using the root-mean-square fluctuation (RMSF). The color scale represents the degree of structural stability, with blue indicating the highest stability and red indicating the lowest stability.

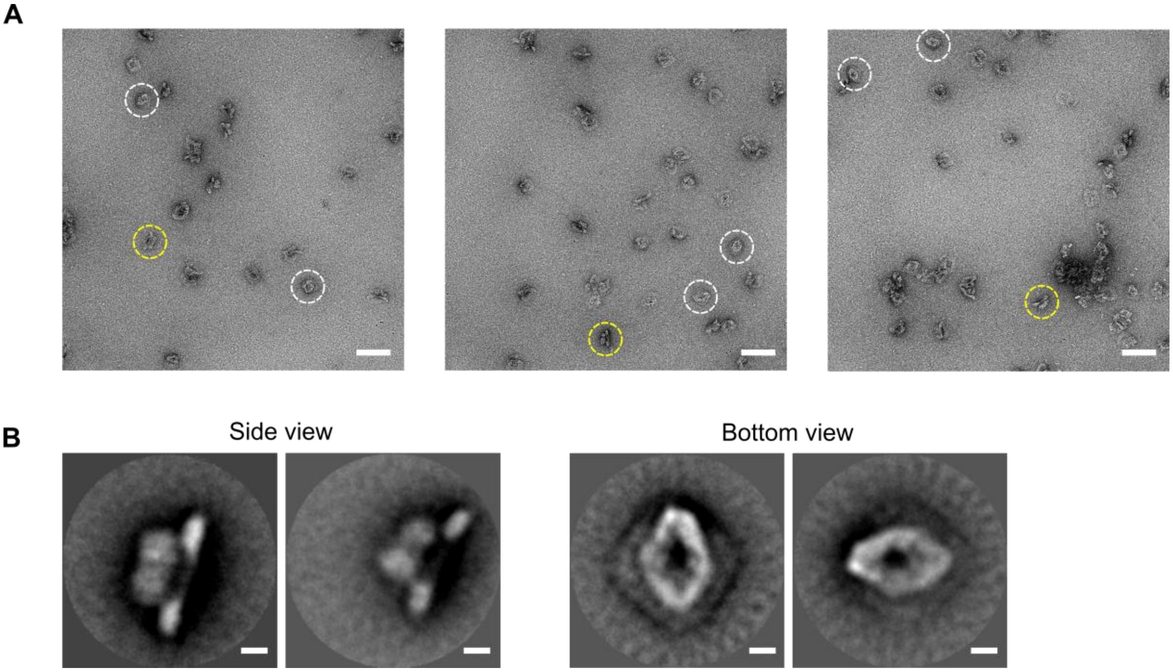


**Fig. S4. TEM images.** (**A**) Representative micrographs of the DNA origami nanopore. Bottom and side views are indicated by white and yellow dashed circles, respectively. Scale bar, 100 nm. (**B**) 2D class averages of the DNA origami nanopore. Scale bar, 10 nm.

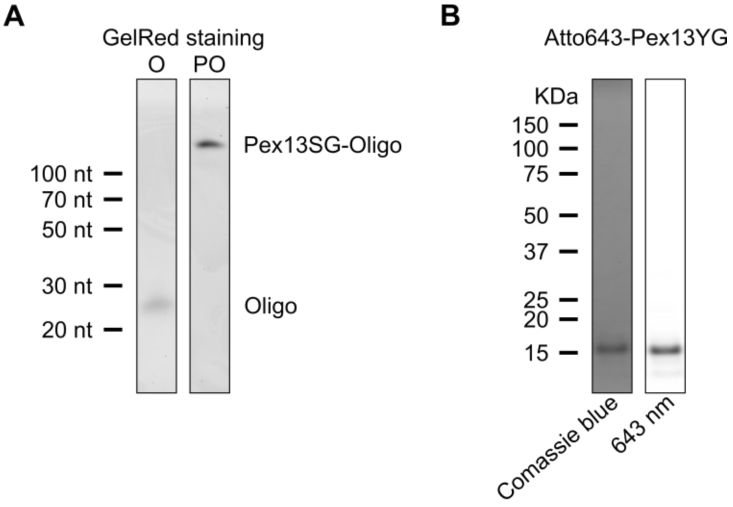


**Fig. S5. Characterization of Pex13 domain conjugation and fluorescent labelling.** (**A**) Denaturing PAGE analysis of the oligonucleotide and Pex13SG–Oligo conjugate, visualized by GelRed staining. (**B**) SDS-PAGE analysis of Atto643-labeled Pex13YG, visualized by Coomassie Blue staining and 643 nm fluorescence, respectively. Pex13YG was fluorescently labelled with Atto643-NHS ester at pH=6.5.

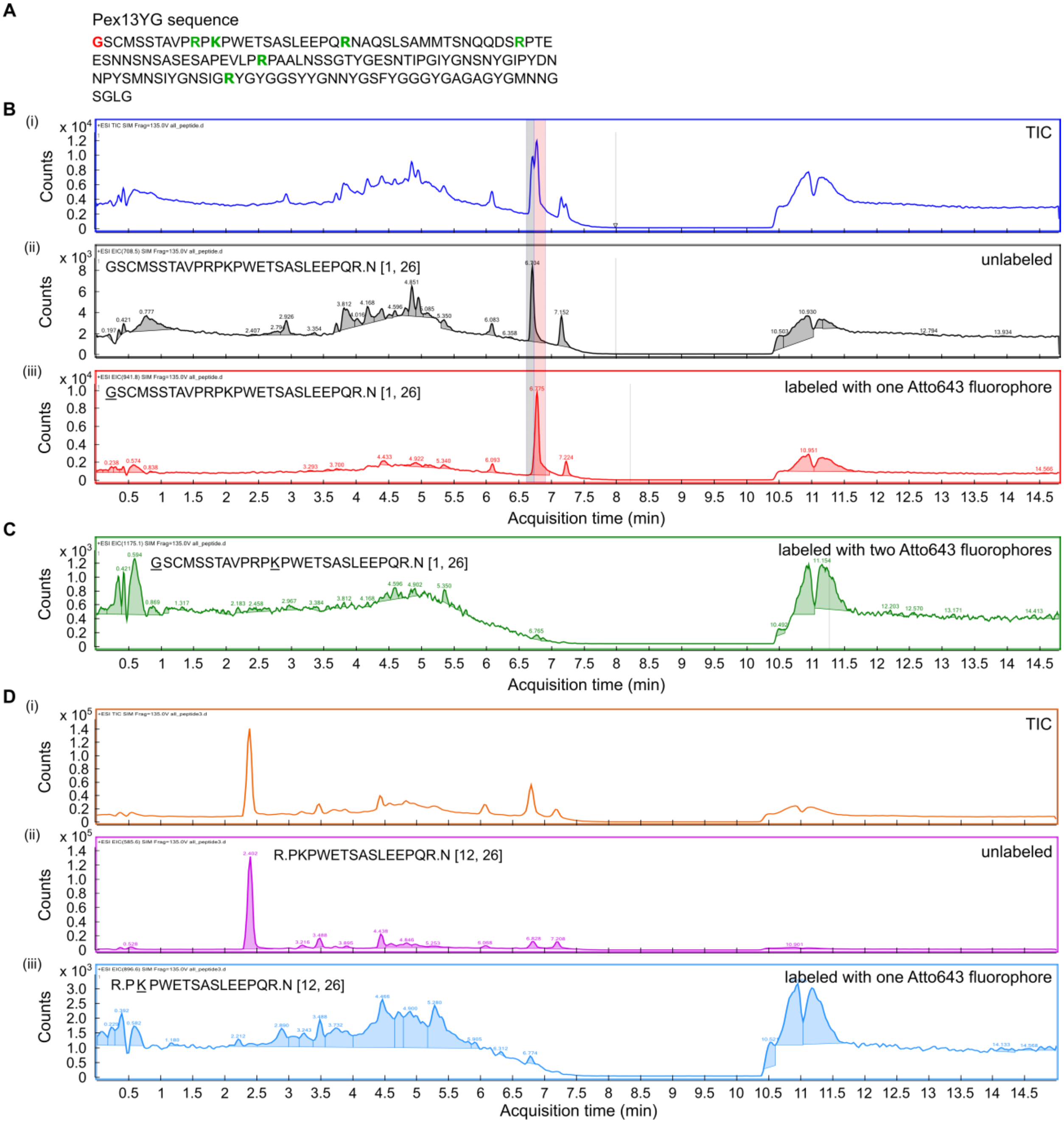


**Fig. S6. LC–MS determination of the Atto643 labelling site and efficiency in Pex13YG.** (**A**) Atto 643-labeled Pex13YG was digested with trypsin. The glycine residue at the N-terminus was conjugated to an Atto 643 fluorophore. Red letter indicates the labelling site, and green letters indicate the trypsin cleavage sites. (**B**) LC-MS analysis of Pex13YG labelled with one Atto 643 fluorophore at the N-terminus, with a labelling efficiency of approximately 65%. The total ion chromatogram (TIC) of the overall peptide population is shown in (i), with the corresponding extracted ion chromatograms (EICs) of the unlabelled peptide and N-terminally Atto 643-labeled peptide shown in (ii) and (iii), respectively. (**C**) The EIC corresponding to (i) in (**B**) shows no evidence of Pex13YG molecules carrying two Atto 643 fluorophores. (**D**) LC-MS analysis shows no evidence of Atto 643 labelling at lysine residues in Pex13YG.

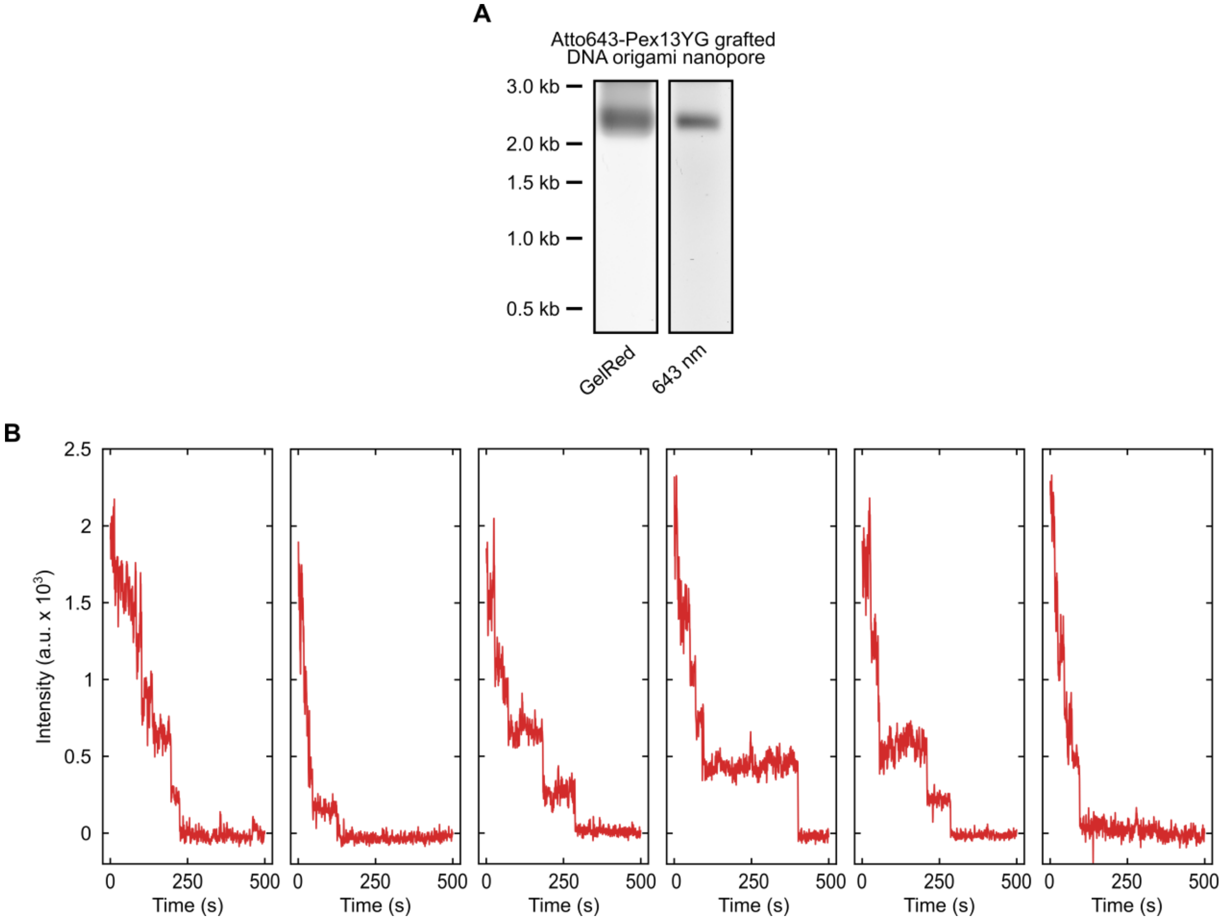


**Fig. S7. Grafting of Atto643–Pex13YG onto DNA origami nanopores and photobleaching of individual pores.** (**A**) Agarose gel electrophoresis analysis of Atto643-Pex13YG grafted DNA origami nanopore, visualized by GelRed staining and 643 nm fluorescence, respectively. (**B**) Representative photobleaching traces of Atto643-Pex13YG grafted onto DNA nanopores.

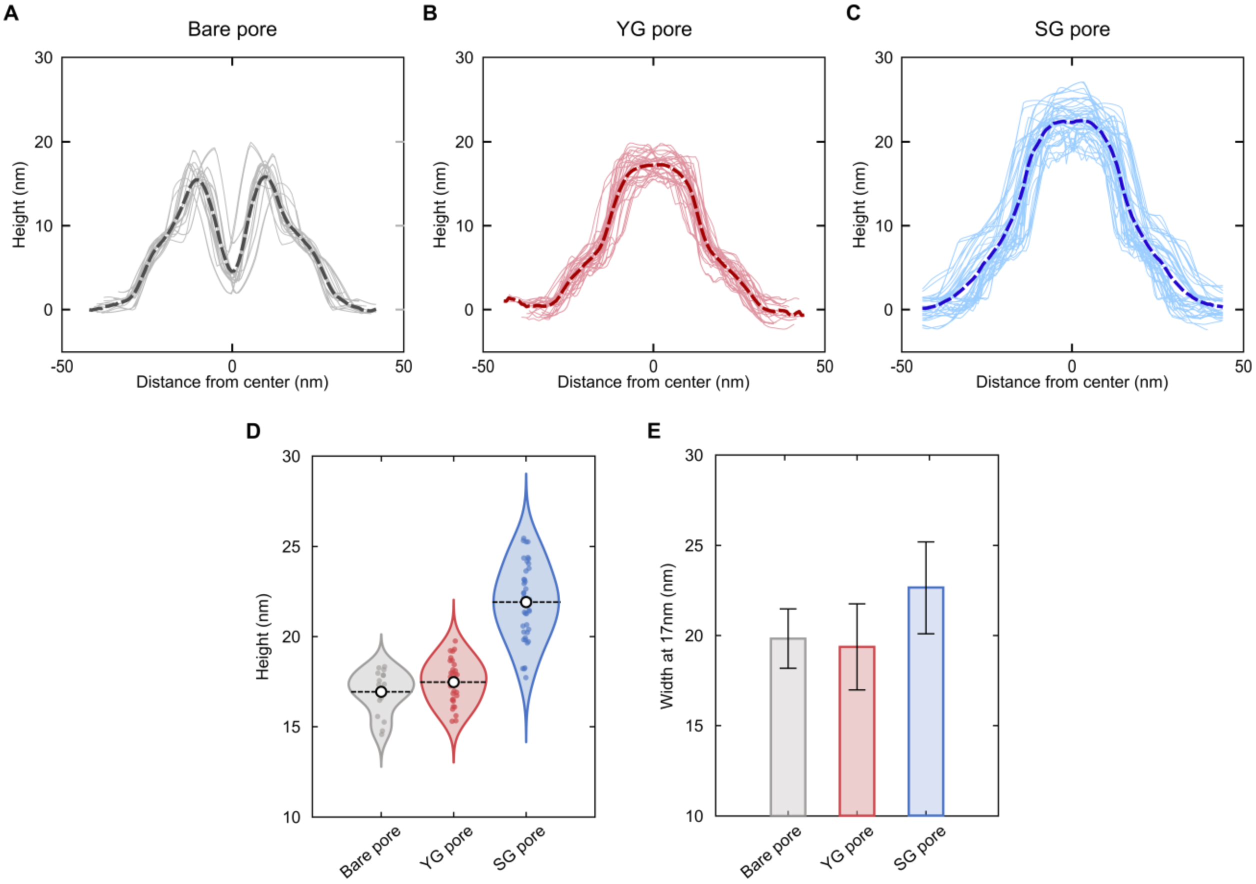


**Fig. S8. AFM cross-sectional height profiles and widths of individual nanopores.** (**A-C**) Quantitative AFM analysis of bare (gray), YG (red), and SG (blue) pores. Solid lines represent cross-sectional height profiles of individual pores. Dashed lines represent the mean cross-sectional height profiles. (**D**) Maximum height measured for these pores. (**E**) Width of the structures measured at a height of 17 nm above background.

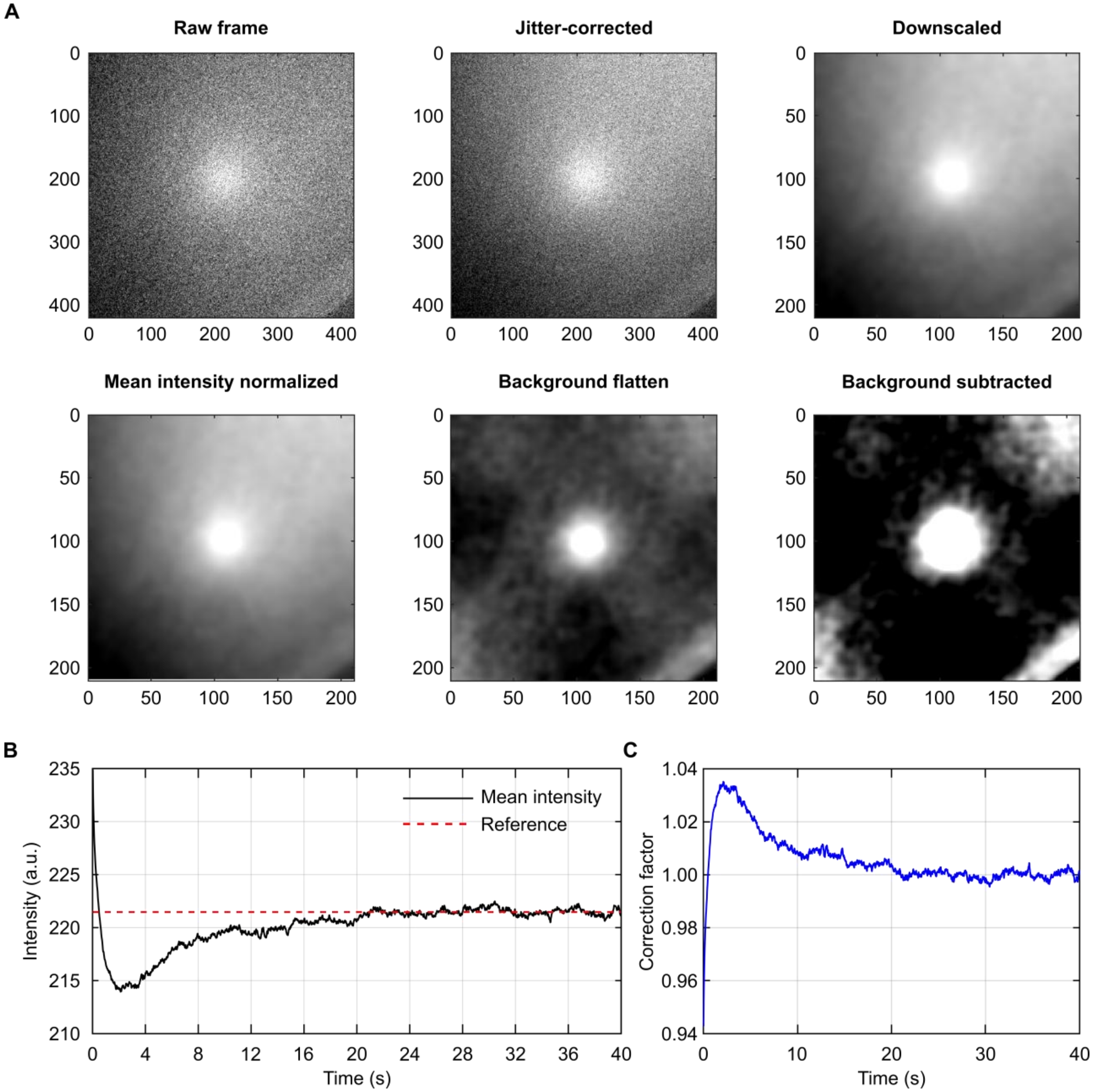


**Fig. S9. Image-processing pipeline for TIRF imaging.** (**A**) Representative images showing successive processing steps, including the raw image, jitter correction, downscaling, mean intensity normalization, background flattening, and background subtraction. The mean intensity normalization step in panel A is further illustrated in panels B and C. (**B**) Mean image intensity as a function of time (black) and the reference intensity (red dashed line) used to calculate the frame-specific correction factors. (**C**) Frame-specific correction curve calculated as the ratio of the reference intensity to the mean image intensity of each frame in panel B, which is subsequently applied to normalize the mean intensity across frames.

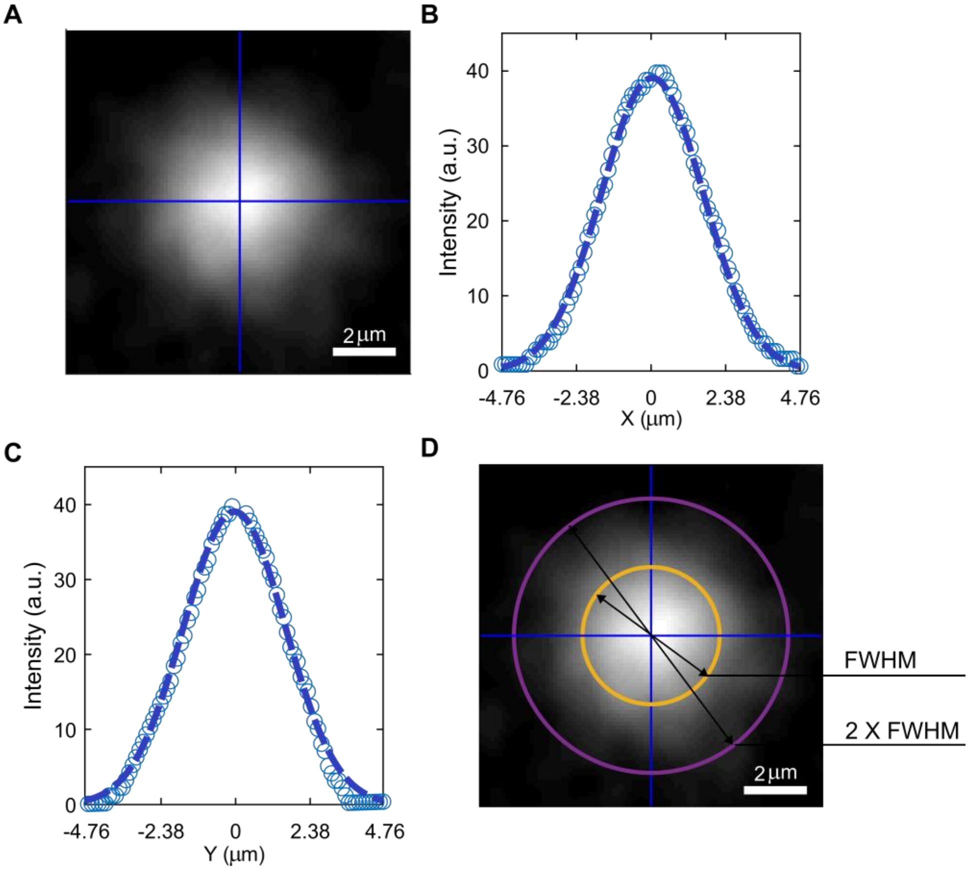


**Fig. S10. Spot detection and fluorescence intensity quantification.** (**A**) TIRF image after temporal and spatial background correction, as described in Fig. S9. (**B**-**C**) Corresponding fluorescence intensity profiles and two-dimensional Gaussian–Lorentzian fits along the x- and y-axes. (**D**) Illustration of the 2 × FWHM region used to calculate the integrated fluorescence intensity from the measured fluorescence intensity of each frame.

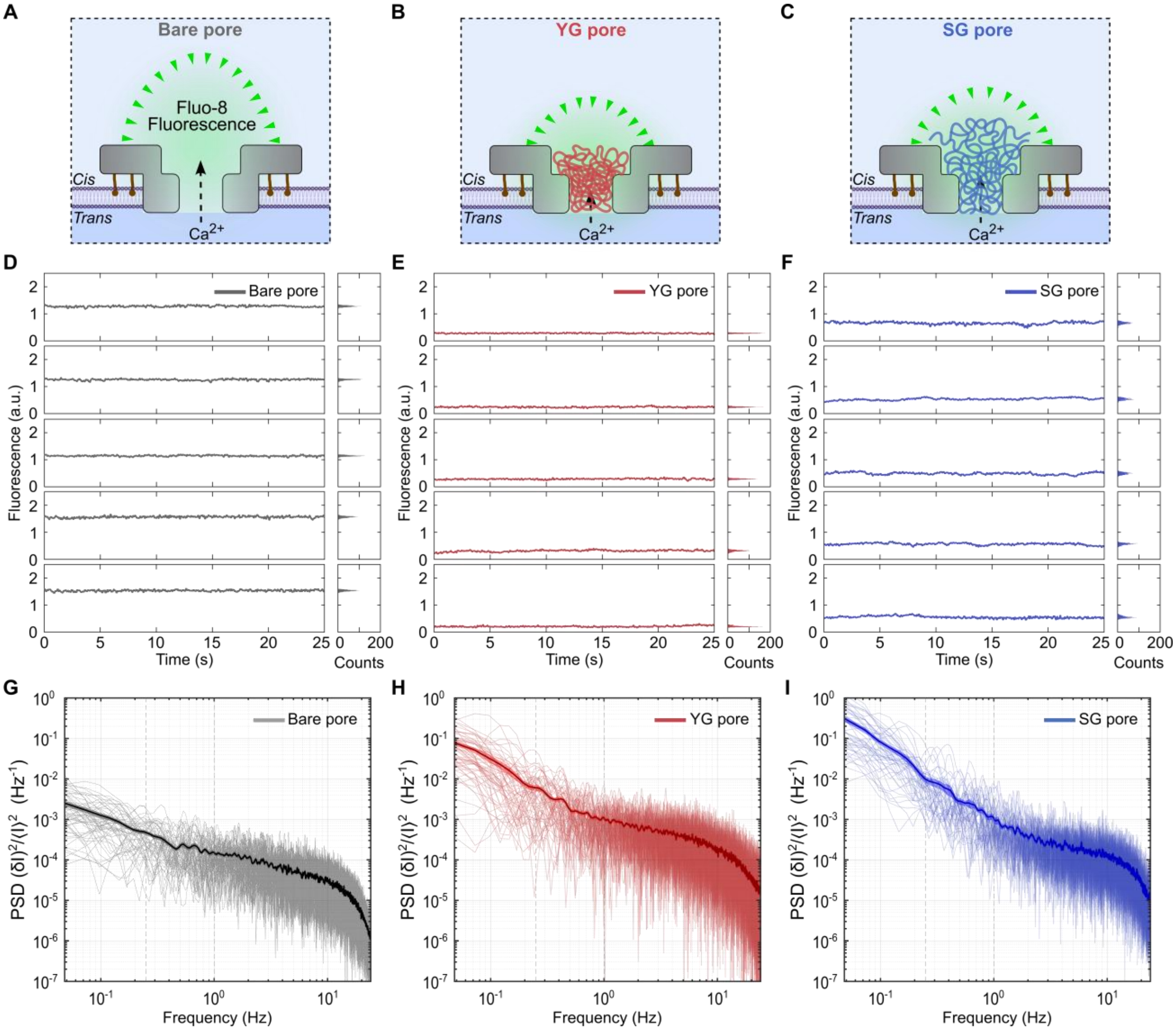


**Fig. S11. Fluorescence traces and power spectral densities of individual bare, YG, and SG pores.** (**A**-**C**) Schematics of bare, YG, and SG pores reconstituted into DIBs for single-pore optical monitoring of $Ca^{2+}$ flux through individual pores. (**D**–**F**) Representative fluorescence traces and intensity distributions from five independent pores of each type. (**G–I**) Individual PSDs (light grey, light red, and light blue) and averaged PSDs (dark grey, dark red, and dark blue) for bare, YG, and SG pores, respectively. Shaded areas indicate s.e.m. Data were obtained from 50 bare, 62 YG, and 48 SG pores.

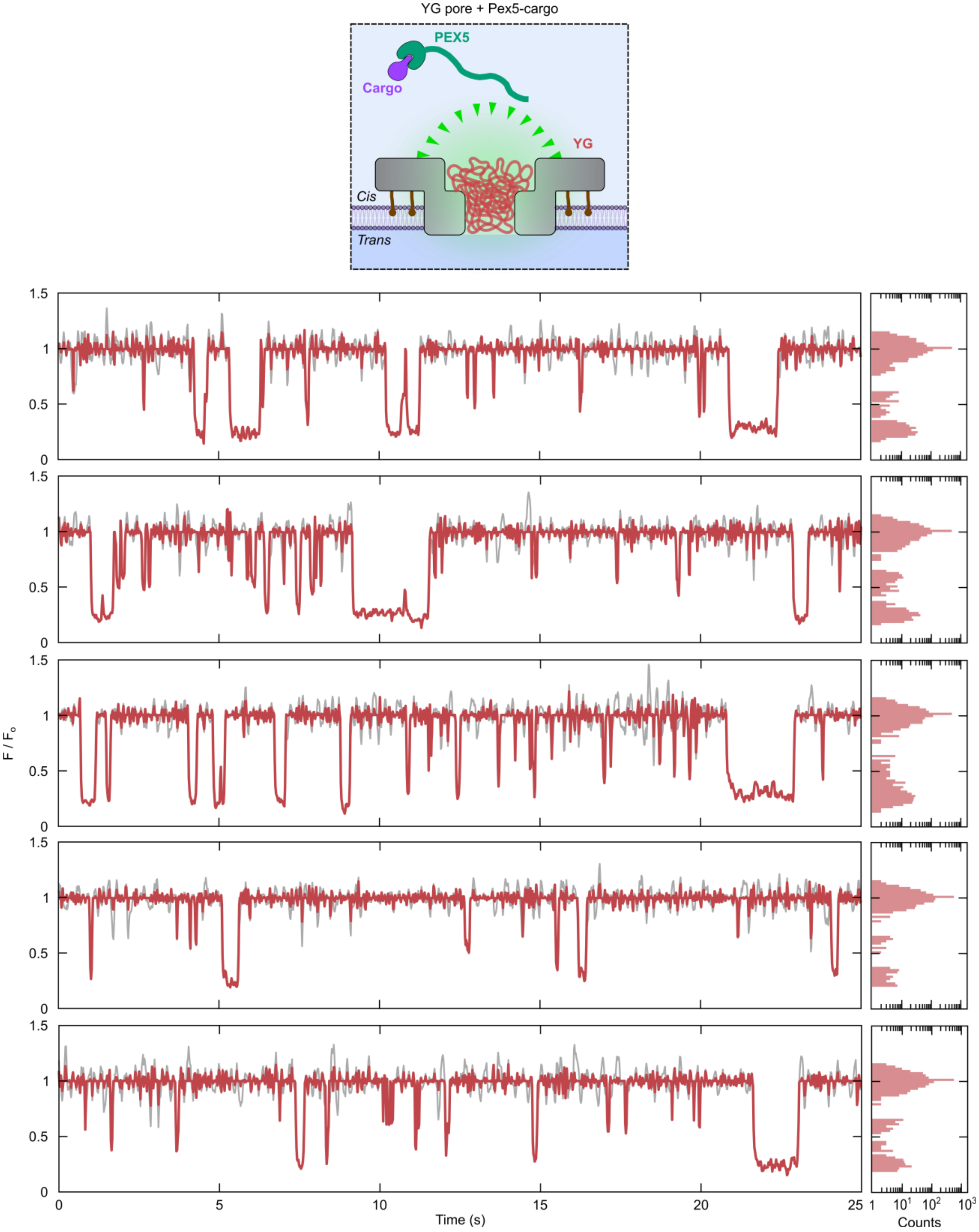


**Fig. S12. Representative normalized fluorescence traces and corresponding intensity distributions for five independent YG pores exposed to Pex5-cargo.**

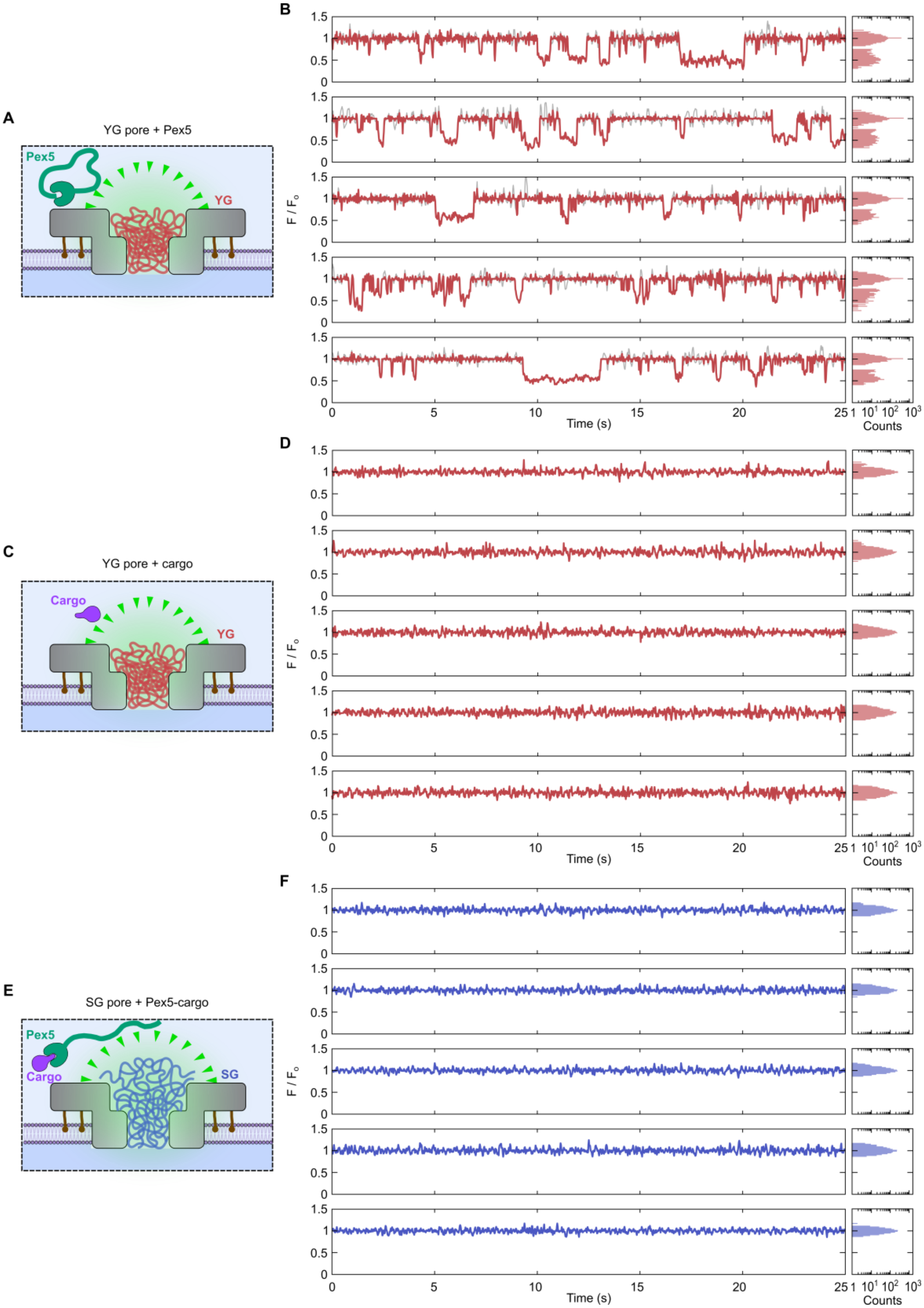


**Fig. S13. Representative normalized fluorescence traces and corresponding intensity distributions** for YG pores exposed to Pex5 alone (**A**-**B**), YG pores exposed to cargo alone (**C**-**D**), or SG pores exposed to Pex5–cargo (**E**-**F**).

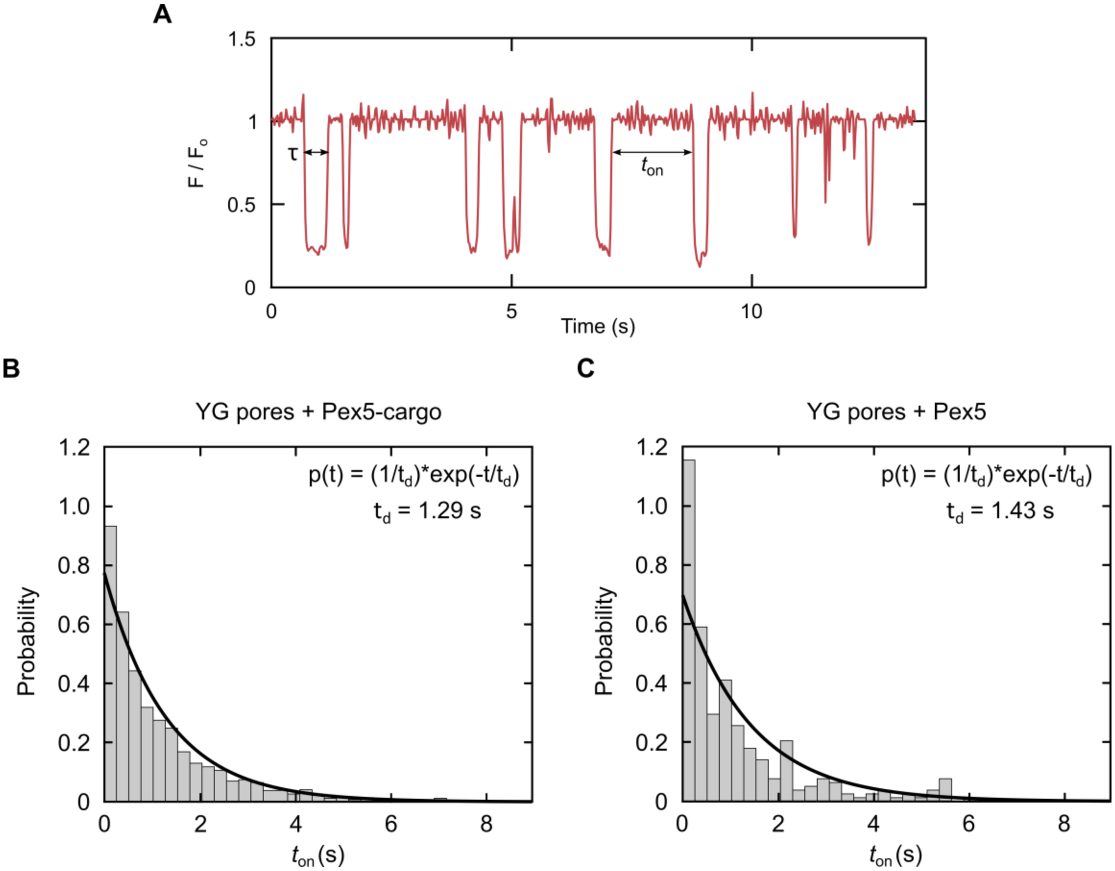


**Fig. S14. Intervals between successive entry events at YG pores.** (**A**) Representative fluorescence trace from a single YG pore exposed to Pex5–cargo, showing the blockade duration ($\tau$) and the interval between successive blockades ($t_{on}$). (**B, C**) Distributions of $t_{on}$ for YG pores exposed to Pex5–cargo (**B**) and to Pex5 alone (**C**), each fitted with a single exponential, $P = A \cdot \exp(-t/t_d)$, giving $t_d$ = 1.29 s and 1.43 s, respectively. The rate at which receptors arrive at the pore is unchanged by cargo loading. Data from 1616 events in (**B**) from 75 pores and 305 events in (**C**) from 42 pores.

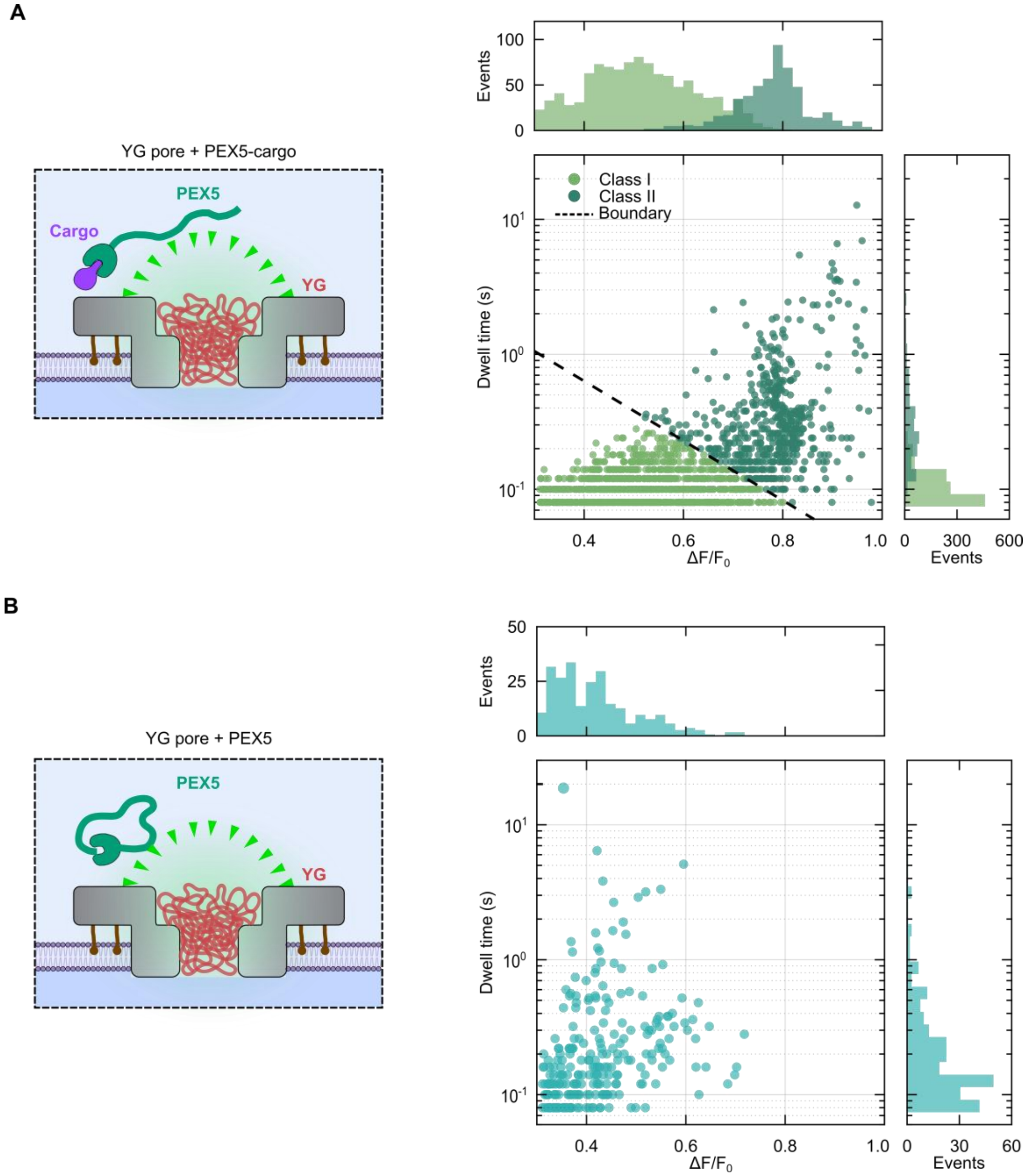


**Fig. S15. Kinetic classes of Pex5 entry at YG pores, with and without cargo.** (**A**) Scatter plot of entry events revealing the correlation between normalized blockade amplitude ($\Delta F/F_0$) and dwell times ($\tau$) for YG pores exposed to Pex5-cargo. Events were separated into Class I (light green) and Class II (dark green) by k-means clustering; the dashed line marks the cluster boundary. Class I, $\Delta F/F_0$ = 0.5 ± 0.1 and $\tau$ = 0.10 s (0.1 – 0.2 s); Class II, $\Delta F/F_0$ = 0.8 ± 0.1 and $\tau$ = 0.3 s (0.1 – 2.0 s). (**B**) Scatter plot of Pex5 alone entry events. $\Delta F/F_0$ = 0.4 ± 0.1 and $\tau$ = 0.2 s (0.1 – 1.2 s). Blockade amplitudes are mean ± SD; dwell times are medians with 5th–95th percentiles. Data were obtained from 75 independent YG pores with Pex5-cargo and 42 independent YG pores with Pex5 alone.

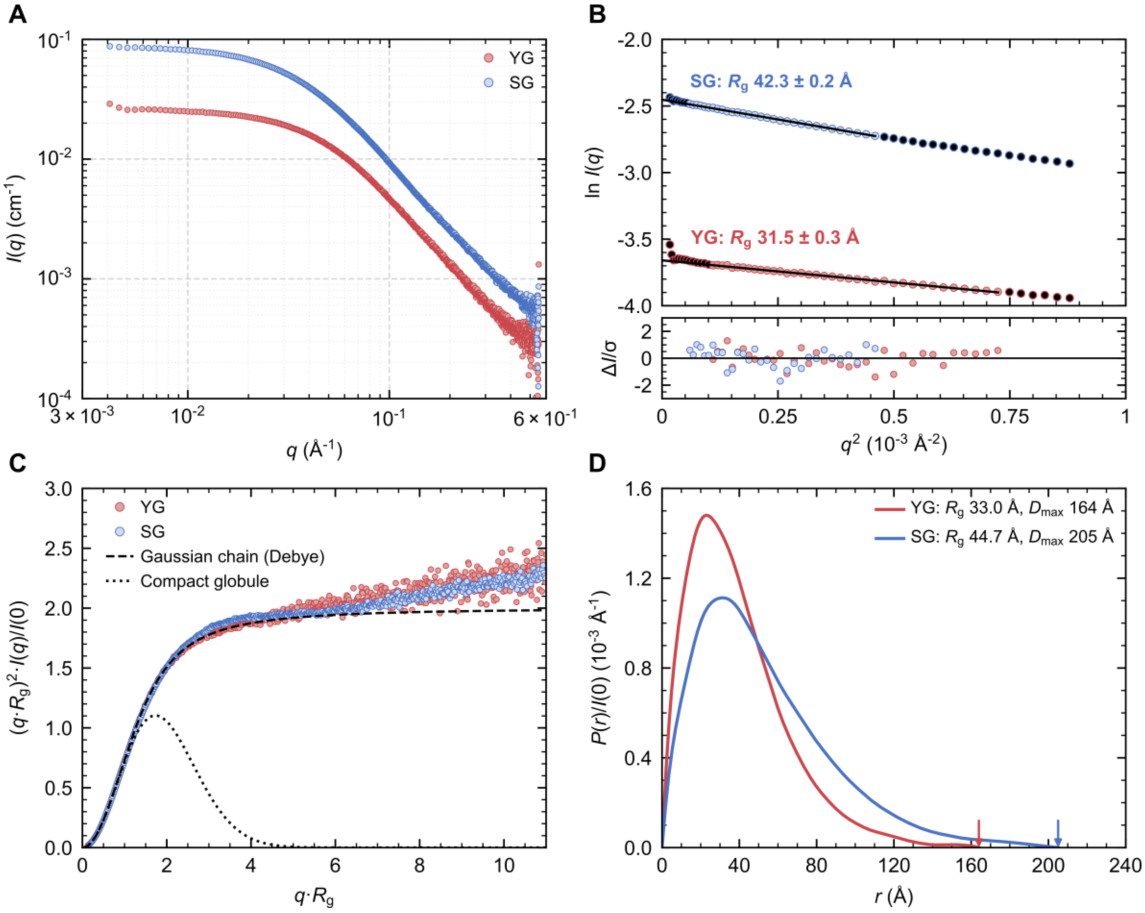


**Fig. S16. SAXS analysis of Pex13YG (wild-type) and Pex13SG (tyrosine-to-serine variant). (A)** Buffer-subtracted scattering profiles on an absolute scale. (**B**) Guinier plots with the resulting radii of gyration ($R_g$). Filled open mark the fitted range ($q \cdot R_g$ 0.33-0.85 for YG, 0.33-0.91 for SG) and black lines are fits. Lower panel shows normalized residuals of the fits. (**C**) Dimensionless Kratky plots compared with a Gaussian chain (Debye function, dashed) and a compact globule (dotted). (**D**) Pair-distance distributions $P(r)/I(0)$ calculated with GNOM, with the resulting real-space $R_g$ and maximum dimension values ($D_{max}$, marked by arrows). SAXS shows that both peroxins are disordered (Kratky plots, panel **C**) and that SG is considerably larger than YG, with an $R_g$ of 4.23 nm for SG versus 3.15 nm for YG from the Guinier analysis (panel **B**), and 4.47 nm versus 3.30 nm from the pair-distance distributions (panel **D**). Real-space $R_g$ values are ~5% larger than Guinier values, as expected for flexible disordered chains. $D_{max}$ is also larger for SG (panel D), although for disordered chains, it is less precisely defined than $R_g$.

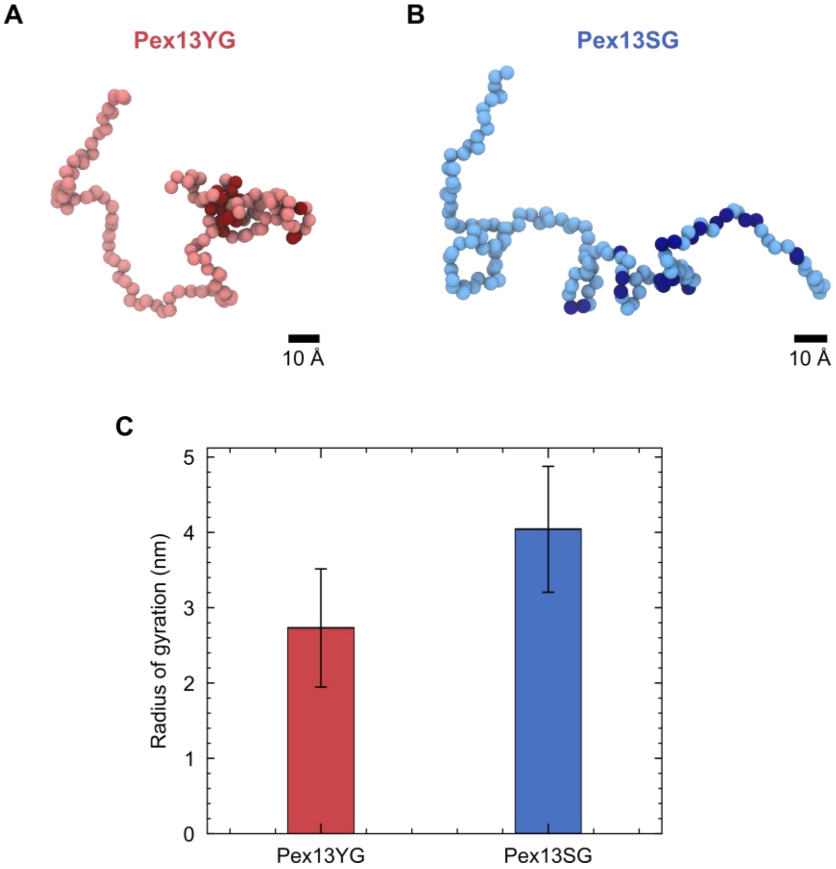


**Fig. S17. Radius of gyration of Pex13YG and Pex13SG from single-chain MD simulations.** (**A-B**) Representative snapshots of Pex13YG and Pex13SG, respectively. The local YG and SG motifs are highlighted in dark colours. (**C**) Radius of gyration of Pex13YG and Pex13SG calculated from single-chain MD simulations using the 1BPA2.1p forcefield. We find values for $R_g$ of 2.73 ± 0.81 nm and 4.04 ± 0.84 nm for the YG and SG peroxins, respectively – consistent with the experimental SAXS data (Fig. S16).

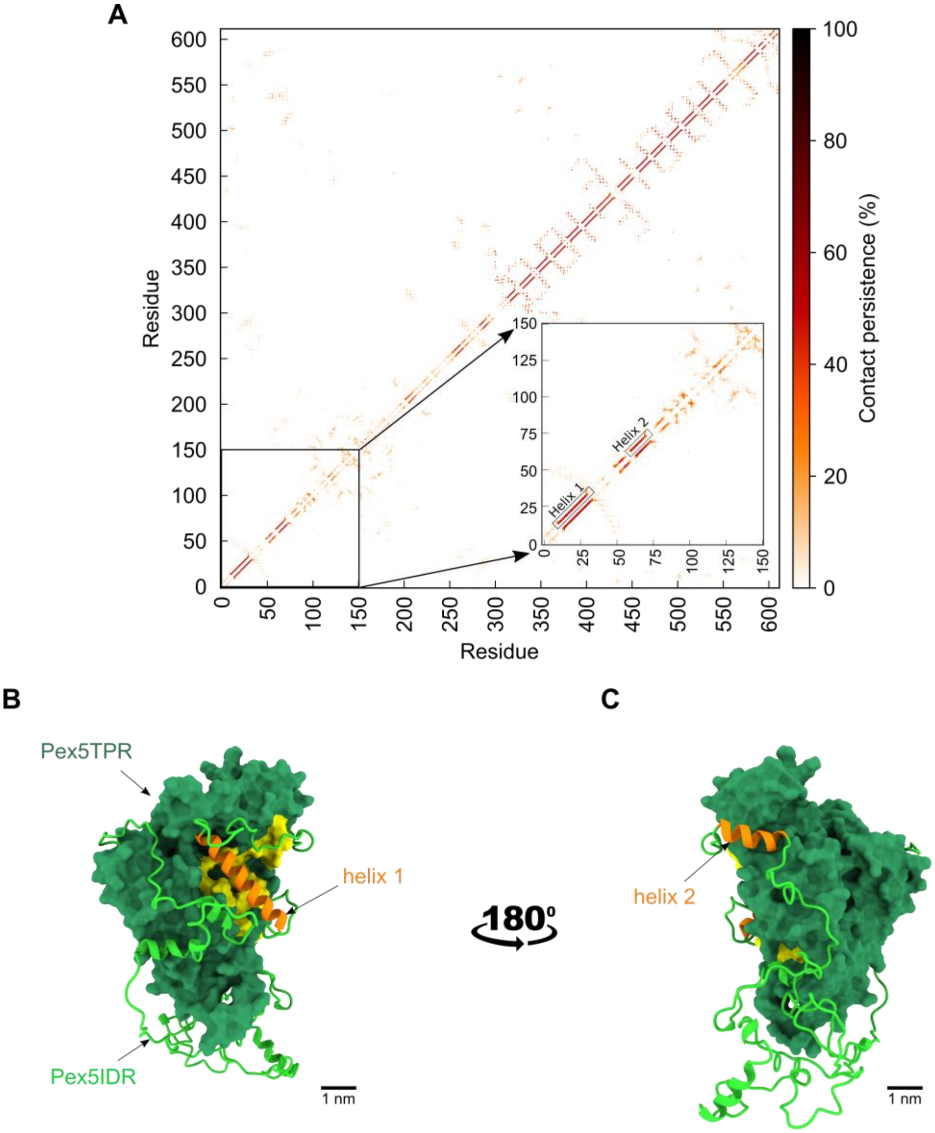


**Fig. S18. All-atom MD simulations of Pex5.** (**A**) Contact map of Pex5, averaged over three independent simulation replicas. The color bar indicates the percentage of simulation time during which each residue pair remained in contacts. The inset shows an enlarged view of residues 1–150, highlighting the two stable helices identified in the simulations: Helix 1 (residues 12–33) and Helix 2 (residues 62–73), both interacting with the Pex5 TPR domain. (**B**) Structural representation of average cargo-free Pex5 structure obtained from the all-atom MD simulations, showing the TPR domain as a dark-green molecular surface with the cargo-binding pocket highlighted in yellow (as well as the IDR in a wire representation). Helix 1 is found to bind to the TPR domain at the cargo-binding pocket. (**C**) The same structure viewed after a 180° rotation about the vertical axis, reveals helix 2 (residues 62–73), which is also bound to the TPR, albeit not at the cargo-binding site. Both helices were identified as stable structures associated with the TPR domain in all-atom simulations. The structure was subsequently coarse-grained using the 1BPA resolution (see MD Methods). Structural visualization was performed using UCSF ChimeraX (*31*).

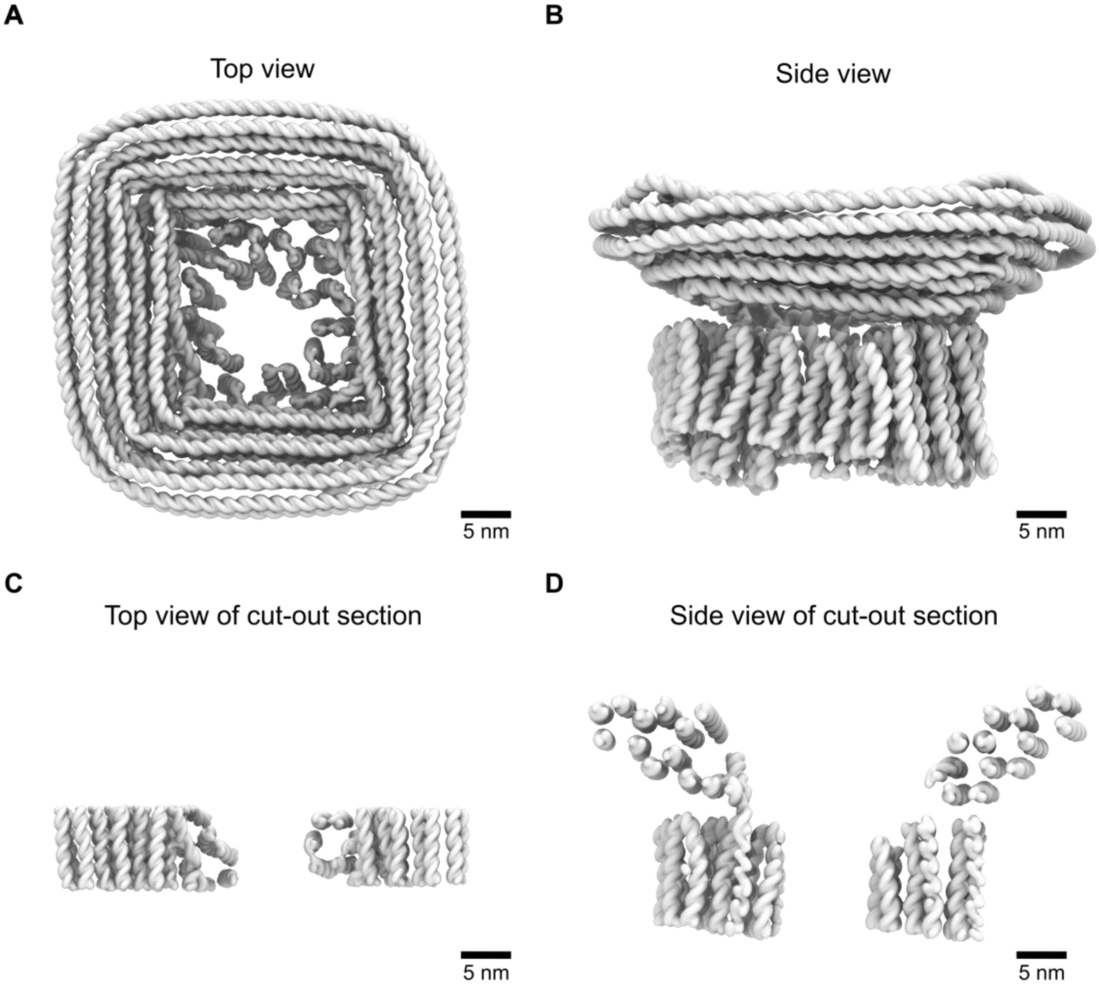



**Fig. S19. Coarse-grained representation of the DNA origami structure.** (**A**) Top view and (**B**) side view of the complete DNA origami structure. (**C**) Top-view and (**D**) side-view visualizations of a cutout section of the DNA origami, revealing its internal architecture. The cutout section has a thickness of 9 nm. The DNA origami was represented using a coarse-grained model with one bead per nucleotide and visualized using the Quicksurf representation in VMD (*32*). The same representation was used throughout the figures to provide a view of the internal organization of the DNA origami structure and the peroxisome-mimic pores.

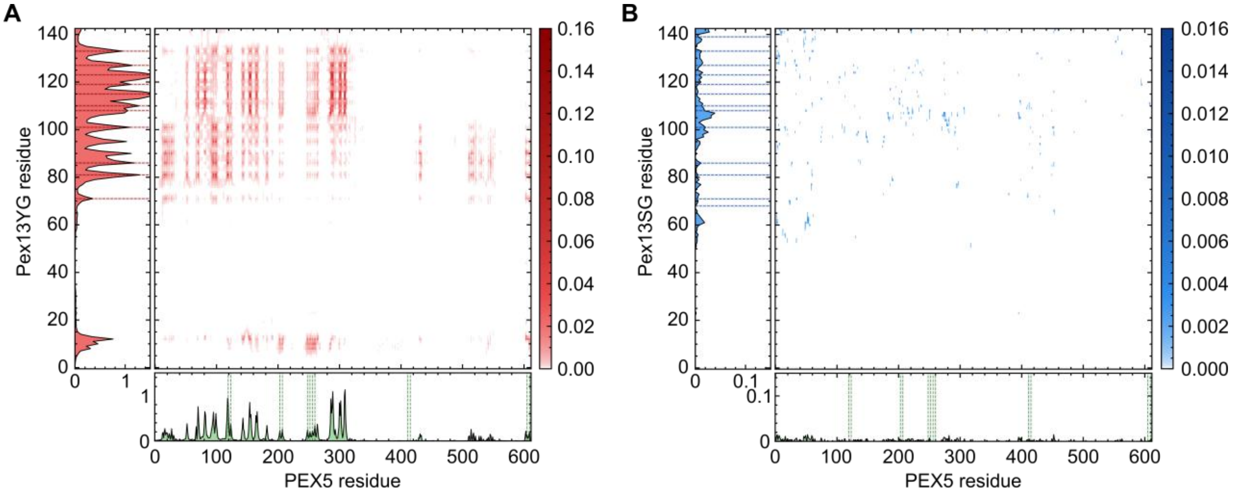


**Fig. S20. Interaction maps between Pex5 and Pex13YG or Pex13SG from the coarse-grained MD simulations. (A)** Pex5 with Pex13YG: contacts form between the aromatic WxxxF/Y motifs of Pex5 and the tyrosine–glycine repeats of Pex13YG. Dashed lines on the Pex13YG residue axis correspond to the location of tyrosine (Y) in the YG motifs. Dashed lines on the Pex5 residue axis correspond to the location of the two aromatic residues in the WxxxF/Y motif. **(B)** Pex5 with Pex13SG: no comparable contacts are formed. Dashed lines along the Pex13SG residue axis correspond to the locations of serine (S) in the SG motifs. Dashed lines on the Pex5 residue axis are as in (**A**).

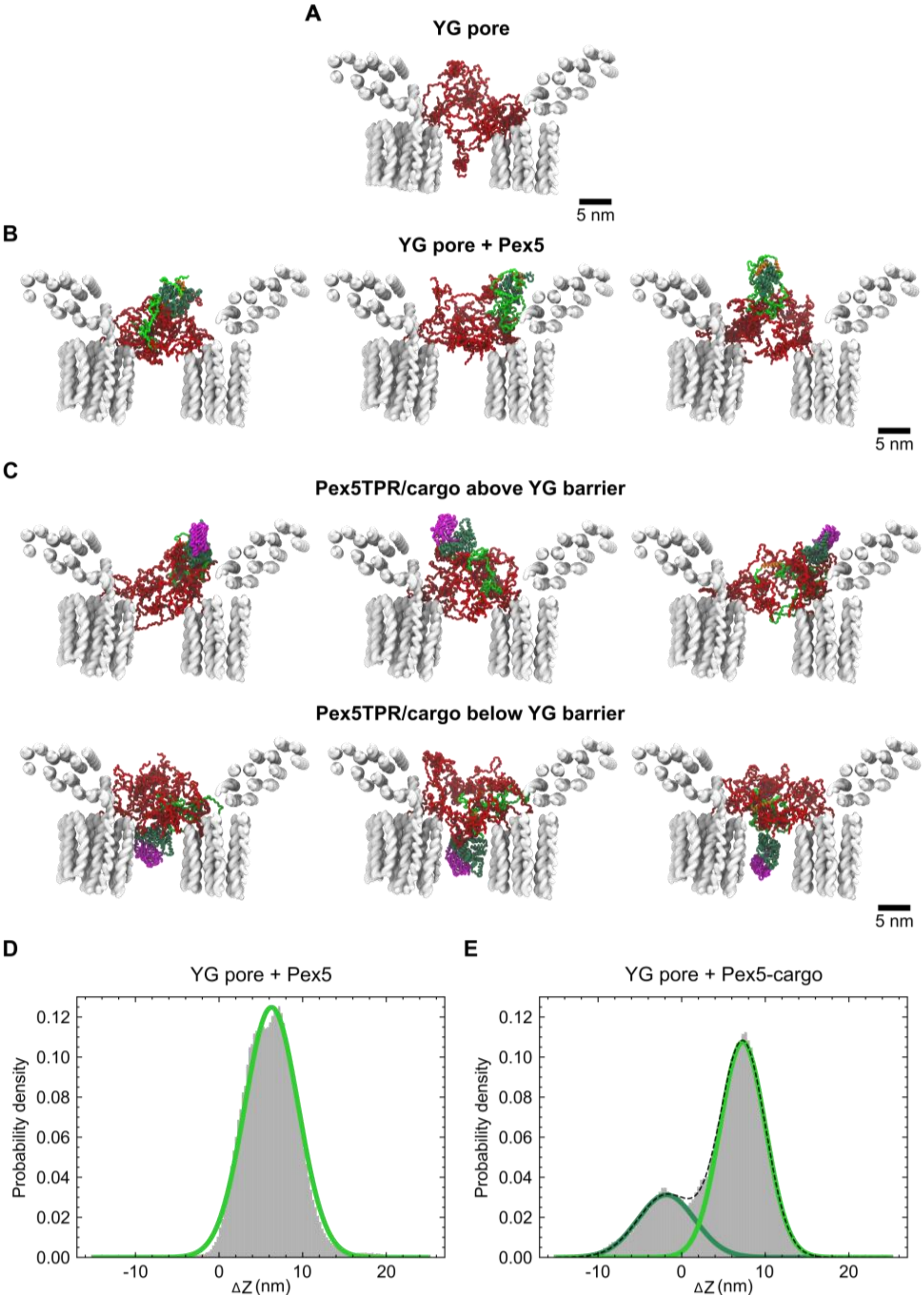


**Fig. S21. Position of Pex5 relative to the Pex13YG barrier in the coarse-grained MD simulations, with and without bound cargo.** **(A)** Representative snapshot of the YG pore alone. **(B)** Representative snapshots of the cargo-free Pex5TPR domain hovering above the YG barrier. (**C**) Representative snapshots of cargo-bound Pex5TPR that was observed to reside either above or below the YG barrier. (**D**) Normalized probability density distribution of the center-of-mass position of the Pex5TPR domain along the z-axis ($\Delta Z$), relative to the center of mass of the YG barrier ($\Delta Z = 0$). The distribution was fitted with a Gaussian, indicating that the TPR domain remains predominantly ~6 nm above the Pex13YG barrier. (**E**) Normalized probability density distribution of the center-of-mass position of the mCherry-SKL cargo along the z-axis ($\Delta Z$), relative to the center of mass of the YG barrier ($\Delta Z = 0$). The distribution is fitted with two Gaussian components, corresponding to two localization states: below the Pex13YG barrier (dark green) and above the Pex13 barrier (light green).

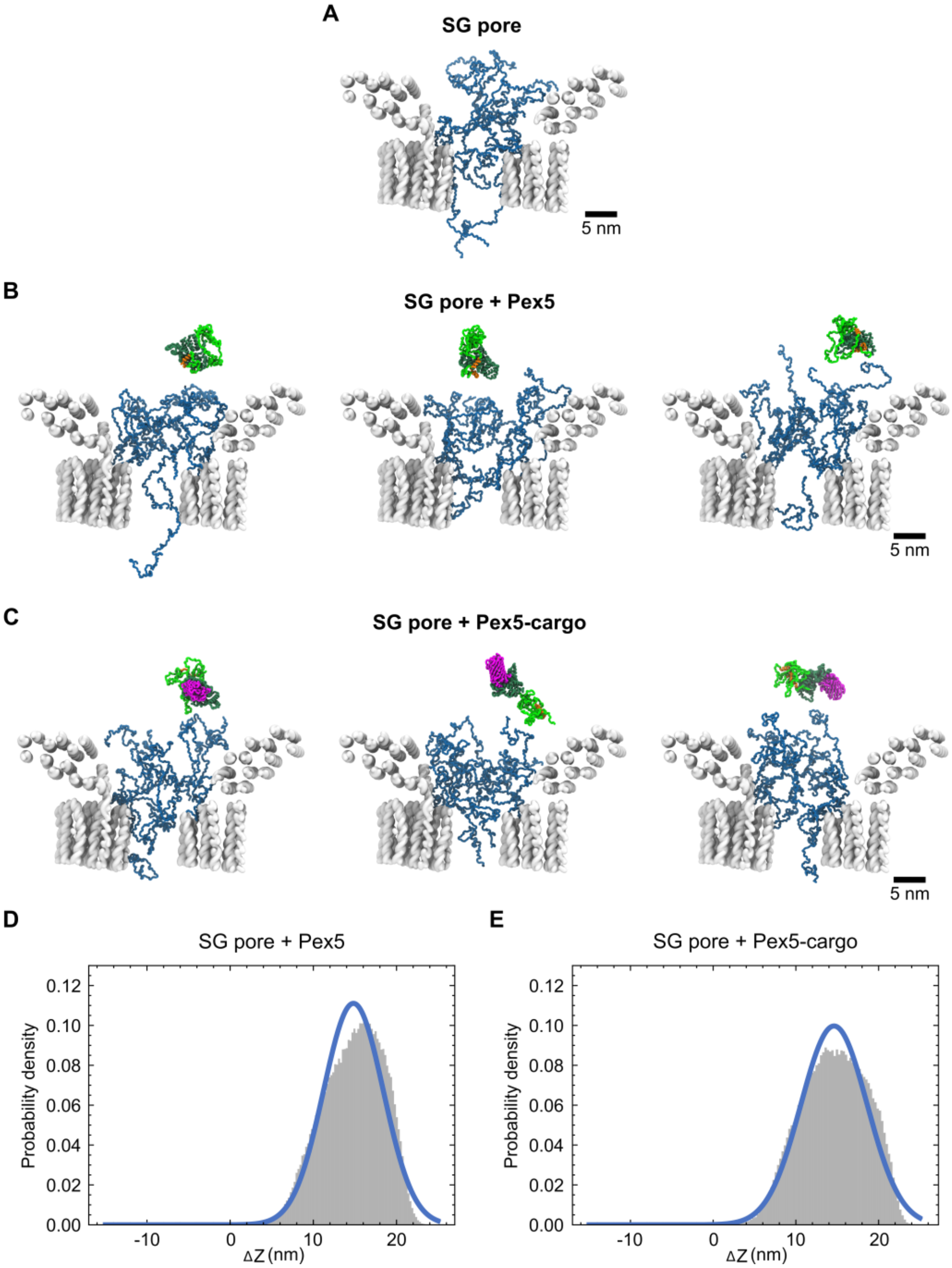


**Fig. S22. Absence of Pex5 entry into the SG barrier in the coarse-grained MD simulations.** (**A**) Representative snapshot of the SG pore alone. (**B**) Representative snapshots of cargo-free Pex5 at the SG pore. (**C**) Representative snapshots of cargo-bound Pex5 at the SG pore. (**D**) Normalized probability density distribution of the center-of-mass position of the Pex5TPR domain along the z-axis ($\Delta Z$), relative to the center of mass of the SG barrier ($\Delta Z = 0$). The distribution is fitted with a single Gaussian and indicates that the TPR domain remains well above the Pex13SG barrier. (**E**) Normalized probability density distribution of the center-of-mass position of the mCherry-SKL cargo along the z-axis ($\Delta Z$), relative to the center of mass of the SG barrier ($\Delta Z = 0$). The distribution is fitted with a single Gaussian, indicating that the mCherry-SKL cargo remains further above the Pex13SG barrier.

#### SI movies

**Movie S1:** Real-time fluorescence recordings from single bare, YG, and SG pores (left) with the corresponding fluorescence traces (right), showing that the grafted pores are substantially dimmer than bare pores.

**Movie S2:** Real-time TIRF imaging of a single YG pore exposed to Pex5–cargo (left) with the corresponding normalized fluorescence trace (right), showing both shallow and deep blockades.

**Movie S3:** Real-time recordings (left) with the corresponding normalized fluorescence traces (right). Entry events occur for YG pores exposed to cargo-free Pex5 (top), but not for YG pores exposed to cargo alone (middle) or SG pores exposed to Pex5–cargo (bottom).

**Movie S4:** MD simulation of cargo-free Pex5 at a YG pore, showing the Pex5TPR domain remaining above the YG barrier.

**Movie S5:** MD simulation of cargo-bound Pex5 at a YG pore, showing the cargo-bound Pex5TPR either above or penetrating through the YG barrier.

**Movie S6:** MD simulation of cargo-free Pex5 at a SG pore, showing no interaction with the SG barrier.

**Movie S7:** MD simulation of cargo-bound Pex5 at an SG pore, no interaction with the SG barrier.

### SI tables

#### Table S1: oligonucleotide sequences

| Name | Sequence (5′→3′) |
| --- | --- |
| plate_core_01 | TTCAGCTAATTGGGCACTGACCAACTTTGCCCTGACCGTTAATCCTGAGA |
| plate_core_02 | GCCAGCAAAATGCCTTTAGC |
| plate_core_03 | GTAATGGGCAATTCATCAATAAAGAAAA |
| plate_core_04 | TTTCCAATCCAAATT |
| plate_core_05 | ATTACCACAGTAGCGACAGAACCCTGAACAGAGCATGTGTAGGGCGTTTTA |
| plate_core_06 | ACGCAATTCTCTGAATTTACCCCGTATAATGGGATGGAGAGGCGTTTTTAACGGGTATTA |
| plate_core_07 | GTAGTAAATGCAGATTAACCAATAGGAATTGTAAA |
| plate_core_08 | AGGTCAACGTAGATTAAATACATACGAGGTTGAG |
| plate_core_09 | AGGAAGTTTCCATTAGTTTGACAGAGCCTAGTACC |
| plate_core_10 | GCTATCTAGCAAGAAACAATGAGATAACTAAAGGAGTCAAAT |
| plate_core_11 | AACCATCGCCCCTCCAAACAGCGGAAATAAGT |
| plate_core_12 | CCAAAAGGAAACAACTTTGAGTA |
| plate_core_13 | AACGCGAGTAAAGAT |
| plate_core_14 | TTTAATTAGACGGTCAATCATTGCATCAAAGATTGTAATCGT |
| plate_core_15 | TAGATTTAAACTTGGGTAAAATACGTCCAATTCGGATAGCGGAATAGGTGTATCACCG |
| plate_core_16 | TTGATGGGGTTTCAGTGCCTTCTTAACAGTTTAAAAAGG |
| plate_core_17 | CTCAGGAGGTTACCACCC |
| plate_core_18 | TCCCTCAGAGCCGCTTACCAGCGCCAAA |
| plate_core_19 | TGAGATTGCACTCCCGACAGTATCGGCCATATAGA |
| plate_core_20 | TTAGATGGACAACAT |
| plate_core_21 | CTACGAAGGCACCAATTCCATCCCATGTGGGTTGA |
| plate_core_22 | TCAGAGGGGGAGGCA |
| plate_core_23 | AGGACTAAAGACTTTCGCAAACACCCTCCGCCAAA |
| plate_core_24 | AAAAATAATTCGCGTCTGAAACAGG |
| plate_core_25 | CTTTCCAGAGCCGTATCAACAAGAACCTACCATAT |
| plate_core_26 | AAACACCACAGATGAACGGTGAAATCAACGCATTAACAAAGG |
| plate_core_27 | AGGAATCACCGTTCTAGCTGTTATAAAT |
| plate_core_28 | ATTCTACTAATAGTAGCGTCACCCTCAGCTTAGCGAAATTT |
| plate_core_29 | AAGAGAATCCCCCTTTCAAATGCTTTCCGACAATGACA |
| plate_core_30 | TTACCGCCTTTCCTCATCCTAATTTACGAAATCAA |
| plate_core_31 | GTAAATATTCATAATCAAAATTCAGAACAGAACCGCGATTTTACCCAGC |
| plate_core_32 | AGCCCTCCTGAGACTCCTTTCAAGAG |
| plate_core_33 | CGTCACCGGCATTTTCGGTCAATAACATCCCTGTAACCCTCAGGAGGTT |
| plate_core_34 | GCTCAACAAGCAAACTCC |

| | |
| --- | --- |
| plate_core_36 | TTATCATCATTGGGCGCATCGTAACTTCGTGCA |
| plate_core_37 | ATATAAAAGCCGCCGCCAGCAAGGATTATGTAGCATTCCACAG |
| plate_core_38 | AAATCAGTCCCAATCAATAATCGGCTGTGCCCAATATAAATA |
| plate_core_39 | GGGACGAAGCCAGCTTTCCGAAAAGATTCAAAAGGAATTACGTAATAGT |
| plate_core_40 | CAGACTGTAGCGCGTGCATTAGGTTGTACAATGCC |
| plate_core_41 | ACCACGGCGCCACCAGAACCAAGTACCAACCAGTA |
| plate_core_42 | TCGATGAACGGTATAAGCAATTATATTTAAACGCCA |
| plate_core_43 | AAGCGGATAAGGGTAACCGA |
| plate_core_44 | GTAAGAGCAACACTTTTGCAAACTTGCGTATATTT |
| plate_core_45 | GGAACAAACGGCGGATTGACCAGTTGCTCAAGCGC |
| plate_core_46 | TATTATATAGAGAGTACCTTTGGATGGCGATCTAAAAACATG |
| plate_core_47 | GAGATCTAATCATCCGCACTT |
| plate_core_48 | AGGTGAATCCAGACATTTCGG |
| plate_core_49 | AACCAAGTACGAGAACAACGAGAAAGCTTGATACCGATCGGTTTATTTCTGTAACAGTT |
| plate_core_50 | TACCAGATAAGCGTCATACATGGC |
| plate_core_51 | GTGTAGAATTCCTGATTATCA |
| plate_core_52 | AGTAATAAAGCTAAATTTCGACGGGATTGAATTAA |
| plate_core_53 | GACAAGAACCGGATAATCGTCAGCAAGCCACCATC |
| plate_core_54 | CAAAAGGGCGACATTCAACCGAACCAGAGCCACCACCGGAACCG |
| plate_core_55 | TGTGAATTACTTAGCCGGAACAAGCCCGCAGAAAAAATCATA |
| plate_core_56 | CGCTTTTGCGGGATTAGCATTAAAGCCTCAAAGTC |
| plate_core_57 | TTAATAAGATGATGGATAGGTCACGTTGTTGAAGCAATAGCG |
| plate_core_58 | TGGTCAATAACCTGGGCTTTGGAGATAAAAACCAACTTAAATTAAAAAT |
| plate_core_59 | CAGGCTGAATATTTAATGCTGTA |
| plate_core_60 | AGATAAGTCCTGAAAATAAGGCAGGCGCATAGGCTTCAGAAAAGCAAGCGTAGCTA |
| plate_core_61 | AGTTGCGAAACAGTGGCTGACCTTCA |
| plate_core_62 | ACTATCGCGTTTTAATTCGAGAGTACGGTTTCGTCGGCGGAT |
| plate_core_63 | TGCGATTAAGGGTTTTAAATGTGAGCGACGAGCGTAAGAGGC |
| plate_core_64 | GAACCTCCCGAAGAAGTGACAGCA |
| plate_core_65 | CAAAGTACAACGGAATTATACATTTTGCTTGTTTA |
| plate_core_66 | TCGGAACGGCGCGAATTATGAAAAAACA |
| plate_core_67 | ACTCATCTTATCCTGTTAAT |
| plate_core_68 | ACAACATTATTTTACAGGTAGGGAGCGGTCTGCCAGTTTGAGTTCTAAGAAAATGT |
| plate_core_69 | GCATGTCGCCCCAAGCCTTCCATTTGCACGTAAAA |
| plate_core_70 | AAAAGATGCGAACCAGACCGGATGTTTTCAACGCCGCGGGGT |
| plate_core_71 | TATCATTTTCCAAGATTTTCATC |
| plate_core_72 | TAATCATCAAAATTTGTAGCCAGCTTTCTGATAAT |
| plate_core_73 | ATTTTCAGTGCGAACG |
| plate_core_74 | TGACGAGCAACAATTTTGTTAAATCAGCTAAAATTAAATCAG |

| | |
| --- | --- |
| plate_core_75 | GTCCAATGGCTTGCAGGGAGTCATACAGGCAAGTG |
| plate_core_76 | CCCGTCGTTGATTCTCCGTGTACAATTTTTGACC |
| plate_core_77 | ACCGATATATTCGGTAATTTTGAACAACCCACAAG |
| plate_core_78 | ATATGGTCACCCTCAGAACCGATAGCCCAAGCCCATAAACAGACGCTAA |
| plate_core_79 | TTAAGAAAGTGTACTGCCCAATTAAGGTGTGAGAATATTCAA |
| plate_core_80 | GCAACGGCTACAGATTTAGCTTGCGGGACCTTTAC |
| plate_core_81 | TAAATTTACACTACTTACCACCATATTATTTA |
| plate_core_82 | TTAGCAAGACGATTGGCCTTGTAAGAGGATAGTTAGCAAACAAGAG |
| plate_core_83 | GTAACAACTTCTGAATAATGGTTAAGAAAATCCGCGACCTGCAAAACGA |
| plate_core_84 | TATTCTGAGTTTTGGTCATTGATTTTGTTCATTTTACGCGCCTGTTTAT |
| plate_core_85 | GACTCCTCAAACAAATAAATC |
| pore_core_01 | CGGCCGGGATCGTGACCTGGATCACTGCCTAACTCACATTAA |
| pore_core_02 | TAAAGTTGTAGCAATGAGTAGAAACAATCGGCGAAACGTA |
| chol_anchor_01 | ACGACGAAGGCCGCATATAATATGATAGAAAGTTCACGTTGAAAAT |
| chol_anchor_02 | ACGACGAAGGCCGCATATCTATCAGTCGTCTTGAGGTCATTTTTGC |
| chol_anchor_03 | ACGACGAAGGCCGCATATTTCAAAAAAGCAATAACATCCAATAAAT |
| chol_anchor_04 | ACGACGAAGGCCGCATATTTTAACGATACAGGAAGTAAGCAGATAGTTCCGAACAAAGT |
| chol_anchor_05 | ACGACGAAGGCCGCATATTTTGCTCCCACCAGAGAAACGCAAAGAC |
| chol_anchor_06 | ACGACGAAGGCCGCATATACTCAACGCAAGGACAAGATT |
| chol_anchor_07 | ACGACGAAGGCCGCATATCTGAACATCAAGTTTCACCAGTAGCACC |
| chol_anchor_08 | ACGACGAAGGCCGCATATGCCACCCCACCGGATTGAGGGAGGGAAG |
| chol_anchor_09 | ACGACGAAGGCCGCATATTGTACCCCACTGAGTGTCTGGAAGTTTC |
| chol_anchor_10 | ACGACGAAGGCCGCATATAAAGTATATATTCATATTACGCAGTATG |
| chol_anchor_11 | ACGACGAAGGCCGCATATAAGTGCCTCAGAGCAATAAGTTTATTTTGTCACAACAGAGCC |
| chol_anchor_12 | ACGACGAAGGCCGCATATAGAGAGATAGCCCCAGGTGAATTATCAC |
| chol_anchor_13 | ACGACGAAGGCCGCATATAATGAAACCATCTTTTGACGGAAATTATTCATTAACTTATTA |
| chol_anchor_14 | ACGACGAAGGCCGCATATGGGAAGCTTTCATCGACTTGAGCCATTTGGGAATTA |
| chol_anchor_15 | ACGACGAAGGCCGCATATTAAGAAACCACCCTCCATTAG |
| chol_anchor_16 | ACGACGAAGGCCGCATATAATGCCCAGCGCAGAATAACGGAATACCCAAAAGAAAGCCAG |
| chol_anchor_17 | ACGACGAAGGCCGCATATATCAGAGAAGAAACCCAATATAGCAATA |
| chol_anchor_18 | ACGACGAAGGCCGCATATAAGGATTTTGACAGATAAAGGTGGCAAC |
| chol_anchor_19 | ACGACGAAGGCCGCATATTACAAAAATAGGAAATAACAGTTGATTC |
| chol_anchor_20 | ACGACGAAGGCCGCATATTAAATGCCAAAAACGCTGAAAAGGTGGCAT |
| chol_anchor_21 | ACGACGAAGGCCGCATATTATAAGTCCACCCTTCAATAGAAAATTC |
| chol_anchor_22 | ACGACGAAGGCCGCATATAATTGAGTAATAAGTACCGAAGCCCTTT |
| chol_anchor_23 | ACGACGAAGGCCGCATATTTTTTGAAATGAATTCAGCTTGCTTTCG |

| | |
|---|---|
| chol_anchor_24 | ACGACGAAGGCCGCATATTTTTAGAATACTTTATATTTTCATTTGG |
| chol_anchor_25 | ACGACGAAGGCCGCATATAAAACTACAAACTAAAATATGCAACTAA |
| chol_anchor_26 | ACGACGAAGGCCGCATATTAATGCCTTTGCTAGCCTTTAATTGTAT |
| chol_anchor_28 | ACGACGAAGGCCGCATATGGAGACAATGCAAAGAATTAGCGCTAAT |
| chol_anchor_29 | ACGACGAAGGCCGCATATAGAGGGTCCGTAATTTAGCAAGGCCGGAAACGTCACATCGAT |
| chol_anchor_30 | ACGACGAAGGCCGCATATACAGTGCGTTCCAGAGGAAACCGAGGAA |
| chol_anchor_31 | ACGACGAAGGCCGCATATAACCTATCTCATTAACTGGCATGATTAA |
| plate-pore_01 | CCATGTTTACCAGTCATTCATTTCAATTTTTAATA |
| plate-pore_03 | CTGCTCATTCAGTGCAAGAAAAATTTTTTACCTGAGCAAATTATAATCATTT |
| no_fluo_anchor_01 | AGCAGCAAATTGAGCAAAATTGGGTGAGTCCGGTA |
| no_fluo_anchor_02 | GCGTTTGATAGCAGGAAGCCTTTATTGT |
| no_fluo_anchor_03 | ACCACCCGTCGAGAACCGTAACGTAATTTGCCAGT |
| no_fluo_anchor_04 | AATGGAACCTGCCTGTTAGTA |
| no_Pex14_anchor_01 | ACGCATATTCATTGTAATCTTCGTAACA |
| no_Pex14_anchor_02 | TAAAGGCTTAGACTATAACGCCATCAGT |
| no_Pex14_anchor_03 | AATGCCAAAAAGAAGTGTCGACTGGCTC |
| no_Pex14_anchor_04 | GAGGGTAAGAGGCTATCATAATAACGGA |
| no_Pex14_anchor_05 | AACGAACCCCTCGTTTACCAGACGACAAATCTACG |
| no_Pex14_anchor_06 | AATTGCTGTCTTTAAAAGAGGAGAACGA |
| no_Pex14_anchor_07 | CTTCAAATAAGAGGGAGGCGCTCAACTT |
| no_Pex14_anchor_08 | AAAGACTTCAAACTTCCATGTTACCTTA |
| no_Pex14_anchor_09 | ATACATTTTTCATGCCCAGCGGATTTGTGTCAGGA |
| no_Pex14_anchor_10 | ATTACCCAGCATGTAGAAAAGGAAGATCTAGGAATACCACTC |
| no_Pex14_anchor_11 | CCTTTTGATAATTTCTTAAACTGACCATTACAGACCTTGCCC |
| Pex13_anchor_top_01 | TTTGCGATTAAGTTGGGTATAGGATGTGCTGCAAGAACAGGATTAGCAGAGCGAGG |
| Pex13_anchor_top_02 | TTTCCGGGCGCGGTTGCGGCTTAGGTTGGGTTATAACAGGATTAGCAGAGCGAGG |
| Pex13_anchor_top_03 | AAACAATAACGACGGCCAGTGCCAAGAACAGGATTAGCAGAGCGAGG |
| Pex13_anchor_top_04 | TTTATAGACTTTCTCGGATAGCTCTCAAACAGGATTAGCAGAGCGAGG |

| | |
|---|---|
| Pex13_anchor_top_05 | TTTCGATCGGTGCGGTTCCCAGTCAACAGGATTAGCAGAGCGAGG |
| Pex13_anchor_top_06 | TTTCTTAAATTTCTGCTCAGAAACAGCGGATCAAAAACAGGATTAGCAGAGCGAGG |
| Pex13_anchor_top_08 | TTTCCAATCGCAAGACGTCTCGTCAACAGGATTAGCAGAGCGAGG |
| Pex13_anchor_top_09 | TTTTAACCTCACCGGAACATTGCCACGGGAACGGAAACAGGATTAGCAGAGCGAGG |
| Pex13_anchor_top_12 | TTTGCTGGCAGCAGCACATCCTCAAACAGGATTAGCAGAGCGAGG |
| no_Pex13_anchor_bottom_01 | TTTATAACTATATGTAACTTTCGCACTCAATCCG |
| no_Pex13_anchor_bottom_02 | TTTCATCACCTTGCTGAACAATGAAAAATCTAAAG |
| no_Pex13_anchor_bottom_03 | TTTATAGCCCGAGATGTCAAATTTTTTCCCCAACGGCAGCACCGTCGGTGGTGCC |
| no_Pex13_anchor_bottom_04 | TTTCTTTCAGAGGTGGAGCCGCTTCTGTAAATCG |
| no_Pex13_anchor_bottom_05 | TTTGCTCAACAGTAGAGAATCGCCATATTTAACA |
| no_Pex13_anchor_bottom_06 | TTTTAGTATCATATGCGTTATACAAATATAAAGCCAAC |
| no_Pex13_anchor_bottom_07 | TTTTTTAGGAGCACTAGAATCCTT |
| no_Pex13_anchor_bottom_08 | TTTACGCCAACATGTAATTTCTGAGAAACAATAA |
| no_Pex13_anchor_bottom_09 | TTTATTAATTACATTATTTGAATTACC |
| no_Pex13_anchor_bottom_10 | TTTCCTTTGCCCGAAAATCAATAT |
| no_Pex13_anchor_bottom_11 | TTTCGCTGAGAAGAGTCAAACAGCTTAGATTAAGA |
| no_Pex13_anchor_bottom_12 | TTTGCCAGCTGGCGAAAGGGGTGAATTCAAATAT |
| no_Pex13_anchor_bottom_13 | TTTCGGATTCAACAAACTGAAGCGTGGATCAAGAAAACAAA |
| no_Pex13_anchor_bottom_14 | TTTCACGCTGAGAGCCAGCCCGCCTGAGCGGGGAATACGGCTGGAGGTG |
| no_Pex13_anchor_bottom_15 | TTTGTCTGGTCAGCAGCAACGTCAGCGTGGTGCTG |
| polyT_bottom_01 | ATTTAATAAACGCGAGGAGCTATTTAGGTTGAGTGTTGTTTTT |
| polyT_bottom_02 | TTTACCGACAAACCTGAGAGATTT |
| polyT_bottom_03 | TTTTTCTTTGCTCGTCCTTACACTGGTTTT |
| polyT_bottom_04 | TTTTTCGTAATCATGTTTCCTGTGTGATTT |
| polyT_bottom_05 | TTTGGTTACCTGCAGCGGTGCCCCCTGTTT |
| polyT_bottom_06 | CAGGGTTGCTCTGGTCAGTTGGCAAATTT |

| | |
|---|---|
| polyT_bottom_07 | TTTTCGAGCCAGTAATACAACAGGCAGAGGCATTTTTT |
| polyT_bottom_08 | GGTCATATTCGCGTCCGTGAGCCTCCTTT |
| polyT_bottom_09 | TTTTTTTTTAATGGAAAAATTCCTCACGAACTCAAAATTACCGAATTTTA |
| polyT_bottom_10 | TTTTTAATGAATGCGGGGAGATTT |
| polyT_bottom_11 | TTTCATCAGACGATCTCACTGCGCGCCTGTGCACTTT |
| polyT_bottom_12 | TTTGAAAACATAGCGATGCTTCCCTTAACAACTAATAGAC |
| polyT_bottom_13 | TTTGGCGGTTTGCGTATGAAAAACGC |
| polyT_bottom_14 | TTTAAAAACCGTCTAATGGGTAAAGGTTTT |
| polyT_bottom_15 | TTTCTAATGAGTGAGCCGCTTTCCTTT |
| polyT_bottom_16 | TTTATCCCACGCAACCAGCTACATATTTTAGTTATTT |
| polyT_bottom_17 | GCCTGGCAGGTAAATTAGAGAATATAAAGTTTT |
| polyT_bottom_18 | ATCGTCTCCTGTTCCCGGGGGAATAAAAGGGACGCCAGAATGCGGCGTTT |
| polyT_bottom_19 | TTTTCCAGCATCCAACAGTGCTTT |
| polyT_bottom_20 | TTTAGTCGGGAACCAGCTGCATTT |
| polyT_bottom_21 | TTTATTTGAGGATTTCTCGTATTAAATTTT |
| polyT_bottom_22 | TTTGAGCCGGAAGCAAGCCTGGGGTGCTTT |
| polyT_bottom_23 | TTTGTTTTTCTTAGACGGGCATTT |
| polyT_bottom_24 | CTAAAGGGCGAGTATAAATCAAAAGATTT |
| polyT_bottom_25 | TTTACAGCTGATTGCCCTTTTCAGTG |
| polyT_bottom_26 | CCGCAAGAAGCCAGCTCCGTGGTTTTTTCAAAGAAAACTAAAAAGCAGAGTCCACTATTAATTT |
| polyT_bottom_27 | TTCACGCTATGGGCGCCAGGGTGTTT |
| polyT_bottom_28 | TTTTCGGCAAAATCCCCGACCGGACCTAATGTAGAA |
| polyT_bottom_29 | TTTTCACAGTTGAGGACCGAGCTCGAATTT |
| polyT_bottom_30 | TTTCCAGTTTGGAACCGCGAGATCATTGCAGGCGAT |
| polyT_bottom_32 | TTTGGCGAAAATCCTGTTTCTGGTTTGAATAAAATAATTACTAGAAAAAGCCTGTTTTT |
| polyT_bottom_33 | TTTTCTGTGGTGCTGATCTAAAATATCTTT |
| polyT_bottom_34 | TTTGGCGTTAAATAAGCCCCAGTGCAGCAAGCGGTC |
| polyT_bottom_35 | TTTGTGTTCAGCAAACATCAGATGCCGTTT |
| polyT_bottom_36 | TTTATTTCATCTTCTTGTGATAAATAATTT |
| polyT_bottom_37 | TTTTCGCTATTAATTTCGACAAAGAAGTACTCGGGTATCCCCA |
| polyT_bottom_38 | TTTAATTGTTATCCGCACACAACATACTTT |
| polyT_bottom_39 | TTTGGCCGTTTTCACAATAGATAATACTTT |
| polyT_bottom_40 | TTTCCAAGTTACAAAATCGCTGATTGCTTTGAATATTT |
| polyT_bottom_41 | GGTCAGTCCATCAACCCAAAACGTCAAAGGGCGTTT |
| polyT_top_01 | TTTAATGCGCGAACTCTTCGCTATTACTTT |
| polyT_top_02 | TTTAACAGGAGGCCGATTAATCAGAGTAACAGTGGTTTAAACACCAGTTCTTATCCGGACT |
| polyT_top_03 | TTTCGGAAAAAGAGAGACAGGAACTTT |

| | |
|---|---|
| polyT_top_04 | CATTGAGGAAGGTTCGATTCTGGCCAACGACAGTGCAGCGATACGTGGCACAGATTT |
| polyT_top_05 | TTTTGACCTGAAAGCGTAAAGAGATAGGCTGCGCAGGCAAAGCGCCATTTTT |
| polyT_top_06 | TTTCAGTCACACGACCAGTTTTCTGCGTGCCGGTTACAAAGAAACCACCA |
| polyT_top_07 | TTTACGACGTTGTAAAATT |
| polyT_top_08 | TTTCTACCTTTTTAACCTCCGGTATGACACTTATCAAAATCATTAACATCCATAACCGAACGAACCACCTTT |
| polyT_top_09 | TTTTATCATTTTGCGGAACAAAGTTTGAGTAACATTTT |
| polyT_top_10 | TTTCCGGCGAACGTGAAGGGAAGAAAGTTT |
| polyT_top_11 | TTTCGTGAACCATCAGTTTTTTGGGGTTTT |
| polyT_top_12 | TTTCGAGGTGCCGTATCGGAACCCTAATTT |
| polyT_top_13 | TTTAATATACAGCGGGAGCTATTT |
| polyT_top_14 | TTTATCCCGTAAAAATGTCCAGACGACGACAA |
| polyT_top_15 | TTTGTCTGTCCATTGATTAGTTTT |
| polyT_top_16 | GAACAATCTATCGGACTTGCCTACTTCTTCACGCATTCACCGAGTAAAAGATTT |
| polyT_top_17 | TTTGGGCGGTTGTGTCGTCAGATGTTT |
| polyT_top_18 | TTTATTGGCAGCACGCGTGGAAATGGCCTACATAACAGGA |
| polyT_top_19 | TTTCAAACCCTCAATCAATACTGAAACGGTCGTTTAGCCCTAAAACATTTT |
| polyT_top_20 | TTTTAATATCCAAAAACGCTCTTT |
| polyT_top_21 | TTTTAACGGAACGTGCGACATAAAAAATTT |
| polyT_top_22 | TTTATGGAAATAATTATTTACTTT |
| polyT_top_23 | TTTTCAACAGTTGAAAGGAAACATGGTGCCCAGCGGCTATTAGTCTTTTTT |
| polyT_top_24 | AGAAATAAAGAAATTGCAGCACGTATTTT |
| polyT_top_25 | TTTAACGTGCTTTCCTCGTTTTGACGGTAGATTGTAATTCAAGAATCCACCGGCTGAAATA |
| polyT_top_26 | TTTAGCAGAACTGCGGCTGGTATCAGGGCGATGGCCCACTATTT |
| polyT_top_27 | TTTCAATATTTTTGATGTTGGGAAGGGTTT |
| polyT_top_28 | ACCGCTTCTGCAGATTCACTTT |
| polyT_top_29 | TTTAGGGCGCGTACTATGGCATAATGGCGCTCCCATGCGCCACGCCGGAAGGGCGCGCTTGGTGGTTCCGAAATTT |
| polyT_top_30 | TTTACACCCGCCCGCCGCTACTTT |
| polyT_top_31 | TTTAGGGAGCCCCCGTGACGGGGAAAGTTT |
| polyT_top_32 | TTTAGTGATGAAAAACGATGCTTT |
| polyT_top_33 | TTTAATAACATCCCTTGCTGGTTT |
| polyT_top_34 | TTTCGCCATTCAGAACCCTTCTTT |
| polyT_top_35 | TTTTGATTGCCGTTCCGGCGGAAGTTGGGTATTCGCACAGGCGGCCTTTTTT |
| polyT_top_36 | TTTCGCCATTAAAAAAGGTCTGAGAGATTT |
| polyT_top_37 | TTTTGTAGCGGTGTAACCACCTTT |
| polyT_top_38 | TTTCGAAAGGAGCGGGCTGGCAAGTTT |
| polyT_top_39 | TTTGTGAGGCGCGTTGCGCAGTGTTTAGAAGATGATGAGCCGCAGAGCGTGTAA |

| | |
|---|---|
| plate_core_35 | CGAATAATCGCTGAACTGCGGATATTCAACTAATGCAGATACGGATAGCAGGCTTAAAAGGCC |
| chol_anchor_27 | ACGACGAAGGCCGCATATGTCTGGAGCGTAACTTAGAGCTTAATTGTCAGGATGTCAGAAG |
| plate-pore_02 | TTTAGAACGTGGACTATTAACAAGGCCGGGTCACTGTTGCCGATAAAATTTTTTGTTTGGATTTTATACCAATCATCGCCT |
| Pex14_anchor_10 | ATTACCCAGCATGTAGAAAAGGAAGATCTAGGAATACCACTCCAGCTAAGGTCAGCGTAATGG |
| Pex14_anchor_11 | CCTTTTGATAATTTCTTAAACTGACCATTACAGACCTTGCCCCAGCTAAGGTCAGCGTAATGG |
| Pex13_anchor_top_07 | CGTTGGGTAATCCTGATTTTCAGAGGTGAGGCGCTGATGCAAATAACAGGATTAGCAGAGCGAGG |
| Pex13_anchor_top_10 | TTTGGTACGCCAGAATCCTGATTTTACGATCGGTTTACCATTAATTGGGCTTTGCCGCCAGCAGTTAACAGGATTAGCAGAGCGAGG |
| Pex13_anchor_top_11 | AATTAACGCGAATTCCATTTCTAACAGGAATTTGTGAGAGAACAGGATTAGCAGAGCGAGG |
| Pex13_anchor_bottom_03 | TTTATAGCCCGAGATGTCAAATTTTTTCCCCAACGGCAGCACCGTCGGTGGTGCCAACAGGATTAGCAGAGCGAGG |
| Pex13_anchor_bottom_07 | TTTTTTAGGAGCACTAGAATCCTTAACAGGATTAGCAGAGCGAGGAACAGGATTAGCAGAGCGAGG |
| Pex13_anchor_bottom_10 | TTTCCTTTGCCCGAAAATCAATATAACAGGATTAGCAGAGCGAGGAACAGGATTAGCAGAGCGAGG |
| Pex13_anchor_bottom_11 | TTTCGCTGAGAAGAGTCAAACAGCTTAGATTAAGAAACAGGATTAGCAGAGCGAGGAACAGGATTAGCAGAGCGAGG |
| Pex13_anchor_bottom_13 | TTTCGGATTCAACAAACTGAAGCGTGGATCAAGAAAACAAAAACAGGATTAGCAGAGCGAGG |
| Pex13_anchor_bottom_14 | TTTCACGCTGAGAGCCAGCCCGCCTGAGCGGGGAATACGGCTGGAGGTGAACAGGATTAGCAGAGCGAGG |
| polyT_bottom_31 | TTTATGTGAGTGAATAACCGTACATACGTTATTCCAGCTGGTCATAGCCATTGCTTTGACGTTAGACTAAATTAGAGCCGTC |

**Table S2: protein sequences of Pex13YG and Pex13SG**

| Construct | Sequence | Notes |
|---|---|---|
| Pex13YG | GSCMSSTAVPRPKPWETSASLEEPQRNAQSLSAMMTSNQQDSRPTEESNNSNSASESAPEVLPRPAALNSSGTYGESNTIPGIYGNSNYGIPYDNNPYSMNSIYGNSIGRYGYGGSYYGNNYGSFYGGGYGAGAGYGMNNGSGLG | GS from TEV cleavage; C introduced for conjugation |
| Pex13SG | GSCMSSTAVPRPKPWETSASLEEPQRNAQSLSAMMTSNQQDSRPTEESNNSNSASESAPEVLPRPAALNSSGTSGESNTIPGISGNSNSGIPSDNNPSSMNSISGNSIGRSGSGGSSSGNNSGSSSGGGSGAGAGSGMNNGSGLG | GS from TEV cleavage; C introduced for conjugation |

**Table S3: functional group modified oligonucleotides**

| **Name** | **Sequence (5′→3′)** |
| --- | --- |
| 3′-amino-modified anti-handles | CCT CGC TCT GCT AAT CCT GTT /3AmMO/ |
| 5′-cholesterol-tag anti-handles | /5Chol-TEG/TAT GCG GCC TTC GTC GT |

**Table S4: SAXS analysis results**

| **Parameter** | **YG** | **SG** |
| --- | --- | --- |
| Guinier $R_g$ (Å) | 31.5 ± 0.3 | 42.3 ± 0.2 |
| Guinier I(0) (1/cm) | 0.0258 | 0.0861 |
| Guinier q range (1/Å) | 0.0105-0.0269 | 0.0078-0.0214 |
| $q \cdot R_g$ range | 0.33-0.85 | 0.33-0.91 |
| $D_{max}$ from P(r) (Å) | 164 | 205 |
| P(r) (GNOM): real-space $R_g$ / I(0) (1/cm) | 33.0 ± 0.3 Å / 0.0259 | 44.7 ± 0.2 Å / 0.0867 |
| P(r) (GNOM): q range (1/Å) / total estimate | 0.0087-0.400 / 0.63 | 0.0082-0.400 / 0.64 |

#### Scaffold sequence

TGATAGACGGTTTTTCGCCCTTTGACGTTGGAGTCCACGTTCTTTAATAGTGGACTCTTGTTCCAAACTGGAACAAC
ACTCAACCCTATCTCGGGCTATTCTTTTGATTTATAAGGGATTTTGCCGATTTCGGAACCACCATCAAACAGGATTTT
CGCCTGCTGGGGCAAACCAGCGTGGACCGCTTGCTGCAACTCTCTCAGGGCCAGGCGGTGAAGGGCAATCAGCT
GTTGCCCGTCTCACTGGTGAAAAGAAAAACCACCCTGGCGCCCAATACGCAAACCGCCTCTCCCCGCGCGTTGGCC
GATTCATTAATGCAGCTGGCACGACAGGTTTCCCGACTGGAAAGCGGGCAGTGAGCGCAACGCAATTAATGTGAG
TTAGCTCACTCATTAGGCACCCCAGGCTTTACACTTTATGCTTCCGGCTCGTATGTTGTGTGGAATTGTGAGCGGAT
AACAATTTCACACAGGAAACAGCTATGACCATGATTACGAATTCGAGCTCGGTACCCGGGGATCCTCAACTGTGAG
GAGGCTCACGGACGCGAAGAACAGGCACGCGTGCTGGCAGAAACCCCCGGTATGACCGTGAAAACGGCCCGCCG
CATTCTGGCCGCAGCACCACAGAGTGCACAGGCGCGCAGTGACACTGCGCTGGATCGTCTGATGCAGGGGGCAC
CGGCACCGCTGGCTGCAGGTAACCCGGCATCTGATGCCGTTAACGATTTGCTGAACACACCAGTGTAAGGGATGT
TTATGACGAGCAAAGAAACCTTTACCCATTACCAGCCGCAGGGCAACAGTGACCCGGCTCATACCGCAACCGCGC
CCGGCGGATTGAGTGCGAAAGCGCCTGCAATGACCCCGCTGATGCTGGACACCTCCAGCCGTAAGCTGGTTGCGT
GGGATGGCACCACCGACGGTGCTGCCGTTGGCATTCTTGCGGTTGCTGCTGACCAGACCAGCACCACGCTGACGT
TCTACAAGTCCGGCACGTTCCGTTATGAGGATGTGCTCTGGCCGGAGGCTGCCAGCGACGAGACGAAAAAACGG
ACCGCGTTTGCCGGAACGGCAATCAGCATCGTTTAACTTTACCCTTCATCACTAAAGGCCGCCTGTGCGGCTTTTTT
TACGGGATTTTTTTATGTCGATGTACACAACCGCCCAACTGCTGGCGGCAAATGAGCAGAAATTTAAGTTTGATCC
GCTGTTTCTGCGTCTCTTTTTCCGTGAGAGCTATCCCTTCACCACGGAGAAAGTCTATCTCTCACAAATTCCGGGAC
TGGTAAACATGGCGCTGTACGTTTCGCCGATTGTTTCCGGTGAGGTTATCCGTTCCCGTGGCGGCTCCACCTCTGA
AAGCTTGGCACTGGCCGTCGTTTTACAACGTCGTGACTGGGAAAACCCTGGCGTTACCCAACTTAATCGCCTTGCA
GCACATCCCCCTTTCGCCAGCTGGCGTAATAGCGAAGAGGCCCGCACCGATCGCCCTTCCCAACAGTTGCGCAGCC
TGAATGGCGAATGGCGCTTTGCCTGGTTTCCGGCACCAGAAGCGGTGCCGGAAAGCTGGCTGGAGTGCGATCTTC
CTGAGGCCGATACTGTCGTCGTCCCCTCAAACTGGCAGATGCACGGTTACGATGCGCCCATCTACACCAACGTGAC
CTATCCCATTACGGTCAATCCGCCGTTTGTTCCCACGGAGAATCCGACGGGTTGTTACTCGCTCACATTTAATGTTG
ATGAAAGCTGGCTACAGGAAGGCCAGACGCGAATTATTTTTGATGGCGTTCCTATTGGTTAAAAAATGAGCTGATT
TAACAAAAATTTAATGCGAATTTTAACAAAATATTAACGTTTACAATTTAAATATTTGCTTATACAATCTTCCTGTTTT
TGGGGCTTTTCTGATTATCAACCGGGGTACATATGATTGACATGCTAGTTTTACGATTACCGTTCATCGATTCTCTT
GTTTGCTCCAGACTCTCAGGCAATGACCTGATAGCCTTTGTAGATCTCTCAAAAATAGCTACCCTCTCCGGCATTAA
TTTATCAGCTAGAACGGTTGAATATCATATTGATGGTGATTTGACTGTCTCCGGCCTTTCTCACCCTTTTGAATCTTT
ACCTACACATTACTCAGGCATTGCATTTAAAATATATGAGGGTTCTAAAAATTTTTATCCTTGCGTTGAAATAAAGG
CTTCTCCCGCAAAAGTATTACAGGGTCATAATGTTTTTGGTACAACCGATTTAGCTTTATGCTCTGAGGCTTTATTGC
TTAATTTTGCTAATTCTTTGCCTTGCCTGTATGATTTATTGGATGTTAATGCTACTACTATTAGTAGAATTGATGCCA
CCTTTTCAGCTCGCGCCCCAAATGAAAATATAGCTAAACAGGTTATTGACCATTTGCGAAATGTATCTAATGGTCAA
ACTAAATCTACTCGTTCGCAGAATTGGGAATCAACTGTTATATGGAATGAAACTTCCAGACACCGTACTTTAGTTGC
ATATTTAAAACATGTTGAGCTACAGCATTATATTCAGCAATTAAGCTCTAAGCCATCCGCAAAAATGACCTCTTATC
AAAAGGAGCAATTAAAGGTACTCTCTAATCCTGACCTGTTGGAGTTTGCTTCCGGTCTGGTTCGCTTTGAAGCTCG
AATTAAAACGCGATATTTGAAGTCTTTCGGGCTTCCTCTTAATCTTTTTGATGCAATCCGCTTTGCTTCTGACTATAA
TAGTCAGGGTAAAGACCTGATTTTTGATTTATGGTCATTCTCGTTTTCTGAACTGTTTAAAGCATTTGAGGGGGATT
CAATGAATATTTATGACGATTCCGCAGTATTGGACGCTATCCAGTCTAAACATTTTACTATTACCCCCTCTGGCAAA
ACTTCTTTTGCAAAAGCCTCTCGCTATTTTGGTTTTTATCGTCGTCTGGTAAACGAGGGTTATGATAGTGTTGCTCTT
ACTATGCCTCGTAATTCCTTTTGGCGTTATGTATCTGCATTAGTTGAATGTGGTATTCCTAAATCTCAACTGATGAAT
CTTTCTACCTGTAATAATGTTGTTCCGTTAGTTCGTTTTATTAACGTAGATTTTTCTTCCCAACGTCCTGACTGGTATA
ATGAGCCAGTTCTTAAAATCGCATAAGGTAATTCACAATGATTAAAGTTGAAATTAAACCATCTCAAGCCCAATTTA
CTACTCGTTCTGGTGTTTCTCGTCAGGGCAAGCCTTATTCACTGAATGAGCAGCTTTGTTACGTTGATTTGGGTAAT
GAATATCCGGTTCTTGTCAAGATTACTCTTGATGAAGGTCAGCCAGCCTATGCGCCTGGTCTGTACACCGTTCATCT
GTCCTCTTTCAAAGTTGGTCAGTTCGGTTCCCTTATGATTGACCGTCTGCGCCTCGTTCCGGCTAAGTAACATGGAG
CAGGTCGCGGATTTCGACACAATTTATCAGGCGATGATACAAATCTCCGTTGTACTTTGTTTCGCGCTTGGTATAAT

CGCTGGGGGTCAAAGATGAGTGTTTTAGTGTATTCTTTTGCCTCTTTCGTTTTAGGTTGGTGCCTTCGTAGTGGCAT
TACGTATTTTACCCGTTTAATGGAAACTTCCTCATGAAAAAGTCTTTAGTCCTCAAAGCCTCTGTAGCCGTTGCTACC
CTCGTTCCGATGCTGTCTTTCGCTGCTGAGGGTGACGATCCCGCAAAAGCGGCCTTTAACTCCCTGCAAGCCTCAG
CGACCGAATATATCGGTTATGCGTGGGCGATGGTTGTTGTCATTGTCGGCGCAACTATCGGTATCAAGCTGTTTAA
GAAATTCACCTCGAAAGCAAGCTGATAAACCGATACAATTAAAGGCTCCTTTTGGAGCCTTTTTTTTGGAGATTTTC
AACGTGAAAAAATTATTATTCGCAATTCCTTTAGTTGTTCCTTTCTATTCTCACTCCGCTGAAACTGTTGAAAGTTGT
TTAGCAAAATCCCATACAGAAAATTCATTTACTAACGTCTGGAAAGACGACAAAACTTTAGATCGTTACGCTAACTA
TGAGGGCTGTCTGTGGAATGCTACAGGCGTTGTAGTTTGTACTGGTGACGAAACTCAGTGTTACGGTACATGGGT
TCCTATTGGGCTTGCTATCCCTGAAAATGAGGGTGGTGGCTCTGAGGGTGGCGGTTCTGAGGGTGGCGGTTCTGA
GGGTGGCGGTACTAAACCTCCTGAGTACGGTGATACACCTATTCCGGGCTATACTTATATCAACCCTCTCGACGGC
ACTTATCCGCCTGGTACTGAGCAAAACCCCGCTAATCCTAATCCTTCTCTTGAGGAGTCTCAGCCTCTTAATACTTTC
ATGTTTCAGAATAATAGGTTCCGAAATAGGCAGGGGGCATTAACTGTTTATACGGGCACTGTTACTCAAGGCACTG
ACCCCGTTAAAACTTATTACCAGTACACTCCTGTATCATCAAAAGCCATGTATGACGCTTACTGGAACGGTAAATTC
AGAGACTGCGCTTTCCATTCTGGCTTTAATGAGGATTTATTTGTTTGTGAATATCAAGGCCAATCGTCTGACCTGCC
TCAACCTCCTGTCAATGCTGGCGGCGGCTCTGGTGGTGGTTCTGGTGGCGGCTCTGAGGGTGGTGGCTCTGAGGG
TGGCGGTTCTGAGGGTGGCGGCTCTGAGGGAGGCGGTTCCGGTGGTGGCTCTGGTTCCGGTGATTTTGATTATGA
AAAGATGGCAAACGCTAATAAGGGGGCTATGACCGAAAATGCCGATGAAAACGCGCTACAGTCTGACGCTAAAG
GCAAACTTGATTCTGTCGCTACTGATTACGGTGCTGCTATCGATGGTTTCATTGGTGACGTTTCCGGCCTTGCTAAT
GGTAATGGTGCTACTGGTGATTTTGCTGGCTCTAATTCCCAAATGGCTCAAGTCGGTGACGGTGATAATTCACCTTT
AATGAATAATTTCCGTCAATATTTACCTTCCCTCCCTCAATCGGTTGAATGTCGCCCTTTTGTCTTTGGCGCTGGTAA
ACCATATGAATTTTCTATTGATTGTGACAAAATAAACTTATTCCGTGGTGTCTTTGCGTTTCTTTTATATGTTGCCAC
CTTTATGTATGTATTTTCTACGTTTGCTAACATACTGCGTAATAAGGAGTCTTAATCATGCCAGTTCTTTTGGGTATT
CCGTTATTATTGCGTTTCCTCGGTTTCCTTCTGGTAACTTTGTTCGGCTATCTGCTTACTTTTCTTAAAAAGGGCTTCG
GTAAGATAGCTATTGCTATTTCATTGTTTCTTGCTCTTATTATTGGGCTTAACTCAATTCTTGTGGGTTATCTCTCTGA
TATTAGCGCTCAATTACCCTCTGACTTTGTTCAGGGTGTTCAGTTAATTCTCCCGTCTAATGCGCTTCCCTGTTTTTAT
GTTATTCTCTCTGTAAAGGCTGCTATTTTCATTTTTGACGTTAAACAAAAAATCGTTTCTTATTTGGATTGGGATAAA
TAATATGGCTGTTTATTTTGTAACTGGCAAATTAGGCTCTGGAAAGACGCTCGTTAGCGTTGGTAAGATTCAGGAT
AAAATTGTAGCTGGGTGCAAAATAGCAACTAATCTTGATTTAAGGCTTCAAAACCTCCCGCAAGTCGGGAGGTTCG
CTAAAACGCCTCGCGTTCTTAGAATACCGGATAAGCCTTCTATATCTGATTTGCTTGCTATTGGGCGCGGTAATGAT
TCCTACGATGAAAATAAAAACGGCTTGCTTGTTCTCGATGAGTGCGGTACTTGGTTTAATACCCGTTCTTGGAATG
ATAAGGAAAGACAGCCGATTATTGATTGGTTTCTACATGCTCGTAAATTAGGATGGGATATTATTTTTCTTGTTCAG
GACTTATCTATTGTTGATAAACAGGCGCGTTCTGCATTAGCTGAACATGTTGTTTATTGTCGTCGTCTGGACAGAAT
TACTTTACCTTTTGTCGGTACTTTATATTCTCTTATTACTGGCTCGAAAATGCCTCTGCCTAAATTACATGTTGGCGTT
GTTAAATATGGCGATTCTCAATTAAGCCCTACTGTTGAGCGTTGGCTTTATACTGGTAAGAATTTGTATAACGCATA
TGATACTAAACAGGCTTTTTCTAGTAATTATGATTCCGGTGTTTATTCTTATTTAACGCCTTATTTATCACACGGTCG
GTATTTCAAACCATTAAATTTAGGTCAGAAGATGAAATTAACTAAAATATATTTGAAAAAGTTTTCTCGCGTTCTTT
GTCTTGCGATTGGATTTGCATCAGCATTTACATATAGTTATATAACCCAACCTAAGCCGGAGGTTAAAAAGGTAGT
CTCTCAGACCTATGATTTTGATAAATTCACTATTGACTCTTCTCAGCGTCTTAATCTAAGCTATCGCTATGTTTTCAA
GGATTCTAAGGGAAAATTAATTAATAGCGACGATTTACAGAAGCAAGGTTATTCACTCACATATATTGATTTATGT
ACTGTTTCCATTAAAAAAGGTAATTCAAATGAAATTGTTAAATGTAATTAATTTTGTTTTCTTGATGTTTGTTTCATC
ATCTTCTTTTGCTCAGGTAATTGAAATGAATAATTCGCCTCTGCGCGATTTTGTAACTTGGTATTCAAAGCAATCAG
GCGAATCCGTTATTGTTTCTCCCGATGTAAAAGGTACTGTTACTGTATATTCATCTGACGTTAAACCTGAAAATCTA
CGCAATTTCTTTATTTCTGTTTTACGTGCAAATAATTTTGATATGGTAGGTTCTAACCCTTCCATTATTCAGAAGTAT
AATCCAAACAATCAGGATTATATTGATGAATTGCCATCATCTGATAATCAGGAATATGATGATAATTCCGCTCCTTC
TGGTGGTTTCTTTGTTCCGCAAAATGATAATGTTACTCAAACTTTTAAAATTAATAACGTTCGGGCAAAGGATTTAA
TACGAGTTGTCGAATTGTTTGTAAAGTCTAATACTTCTAAATCCTCAAATGTATTATCTATTGACGGCTCTAATCTAT
TAGTTGTTAGTGCTCCTAAAGATATTTTAGATAACCTTCCTCAATTCCTTTCAACTGTTGATTTGCCAACTGACCAGA
TATTGATTGAGGGTTTGATATTTGAGGTTCAGCAAGGTGATGCTTTAGATTTTTCATTTGCTGCTGGCTCTCAGCGT

GGCACTGTTGCAGGCGGTGTTAATACTGACCGCCTCACCTCTGTTTTATCTTCTGCTGGTGGTTCGTTCGGTATTTTT
AATGGCGATGTTTTAGGGCTATCAGTTCGCGCATTAAAGACTAATAGCCATTCAAAAATATTGTCTGTGCCACGTA
TTCTTACGCTTTCAGGTCAGAAGGGTTCTATCTCTGTTGGCCAGAATGTCCCTTTTATTACTGGTCGTGTGACTGGT
GAATCTGCCAATGTAAATAATCCATTTCAGACGATTGAGCGTCAAAATGTAGGTATTTCCATGAGCGTTTTTCCTGT
TGCAATGGCTGGCGGTAATATTGTTCTGGATATTACCAGCAAGGCCGATAGTTTGAGTTCTTCTACTCAGGCAAGT
GATGTTATTACTAATCAAAGAAGTATTGCTACAACGGTTAATTTGCGTGATGGACAGACTCTTTTACTCGGTGGCCT
CACTGATTATAAAAACACTTCTCAGGATTCTGGCGTACCGTTCCTGTCTAAAATCCCTTTAATCGGCCTCCTGTTTAG
CTCCCGCTCTGATTCTAACGAGGAAAGCACGTTATACGTGCTCGTCAAAGCAACCATAGTACGCGCCCTGTAGCGG
CGCATTAAGCGCGGCGGGTGTGGTGGTTACGCGCAGCGTGACCGCTACACTTGCCAGCGCCCTAGCGCCCGCTCC
TTTCGCTTTCTTCCCTTCCTTTCTCGCCACGTTCGCCGGCTTTCCCCGTCAAGCTCTAAATCGGGGGCTCCCTTTAGG
GTTCCGATTTAGTGCTTTACGGCACCTCGACCCCAAAAAACTTGATTTGGGTGATGGTTCACGTAGTGGGCCATCG
CCC
